# A transport-independent role for importin-β ensures proper ribosome biogenesis and translation

**DOI:** 10.64898/2026.11.27.769725

**Authors:** Enrico Calvanese, Min Jia, Roxanne K. May, Olivia Xie, Andres V. Reyes, Shou-Ling Xu, Yangnan Gu

**Affiliations:** Department of Plant and Microbial Biology, University of California, Berkeley, CA 94720, USA; Department of Biology and Carnegie Mass Spectrometry Facility, Carnegie Institution for Science, Stanford, CA 94305, United States

## Abstract

Nuclear transport receptors of importin-β family are best known for shuttling cargo across the nuclear envelope. Here, we show that Arabidopsis IMPORTIN-β 2 (IMB2) carries an essential, transport-independent function in nuclear maturation of pre-60S particles during ribosomal large-subunit biogenesis. In *imb2* mutants, immunity-induced transcriptional reprogramming is uncoupled from protein accumulation. Proximity labeling identified IMB2 association with ribosomal proteins, and fluorescence imaging revealed nucleolar enlargement and pre-60S hyperaccumulation upon IMB2 loss. Mechanistically, IMB2 binds pre-60S-associated NUG2, a maturation-checkpoint GTPase, at the nucleolus–nucleoplasm interface, shifting NUG2’s partitioning to enable translocation of the NUG2–pre-60S complex into the nucleoplasm, a key step in 60S maturation. Without IMB2, immature 60S subunits are retained in the nucleolus or escape prematurely as defective particles, causing ribosome stalling at the translation start codon and suppressing global translation. This work uncovers an unexpected role of importin-β in directing subnuclear protein translocation as a regulatory node in ribosome biogenesis.

## Introduction

Eukaryotic cells coordinate gene expression and cellular responses by selectively transporting regulatory molecules between the nucleus and cytoplasm^1,2^. This nucleocytoplasmic trafficking is carried out by members of the karyopherin superfamily, also known as nuclear transport receptors (NTRs), which recognize specific cargo proteins and facilitate their passage through nuclear pore complexes (NPCs)^3–5^. The karyopherin-β family, comprising importins (IMBs), exportins (XPOs), and bidirectional transporters, forms the core machinery for nuclear transport by directly interacting with the selective barriers of the NPC central channel^6,7^. While canonical nuclear import pathways often involve karyopherin-α adaptors that bridge nuclear localization signal (NLS)-containing cargo with karyopherin-β transporters, karyopherin-β proteins can independently recognize and shuttle substrates without the need for karyopherin-α^4,8–10^.

The karyopherin-β family has undergone substantial evolutionary diversification, comprising 19 members in humans and 18 in *Arabidopsis thaliana*^4,11,12^. These karyopherin-β proteins have acquired specialized functions that are essential for plant development, physiology, and environmental adaptation^12^. For example, XPO5/HASTY regulates microRNA biogenesis, its cell-to-cell mobility, and plant response to nitrogen starvation^13–16^; IMB1 and SAD2 mediate drought and abscisic acid responses^17,18^; IMB2 promotes the association of miRNAs with AGO1 in a transport-independent manner^19^; IMB3/KETCH1 imports key ribosomal proteins required for growth^20^; and XPO1A, XPO4, IMB2, and MOS14 contribute to stress tolerance and immune regulation^21–23,24^. Phylogenetic analyses suggest that most karyopherin-β lineages arose before the last eukaryotic common ancestor, implying that they carry out ancient functions that predate the establishment of the nuclear transport system^5,25^.

Indeed, recent discoveries have broadened the functional landscape of karyopherin-β proteins beyond their canonical roles in nuclear transport. In both animal and plant systems, specific karyopherin-β family members act as molecular chaperones that modulate the assembly and disassembly of biomolecular condensates^26–28^ — dynamic, membrane-less compartments that form through multivalent interactions among proteins and nucleic acids and organize diverse cellular processes, including transcriptional regulation, RNA metabolism, and stress granule formation^29,30^. Although essential for cellular functions, dysregulation may transform biomolecular condensates from adaptive regulatory structures into toxic assemblies that seriously compromise cellular function and organismal health, leading to devastating systemic disorders^31^. Emerging evidence indicates that karyopherin-β transporters play a critical role in preventing such deleterious phase transitions by selectively interacting with condensate-forming proteins and promoting their proper dissolution, thereby safeguarding cellular homeostasis^26–28,31^. In humans, karyopherin-β2 exemplifies this regulatory mechanism through its selective interaction with FUS, an RNA-binding protein with a prion-like domain susceptible to pathological condensation. By directly binding with FUS, karyopherin-β2 prevents its aberrant formation of cytotoxic stress granules linked to neurodegenerative diseases^27,28,32,33^. Analogously, in plants, our recent work revealed that the karyopherin-β protein KA120 suppresses the spontaneous condensation of the MOS4-Associated Complex (MAC), a core component of the mRNA splicing machinery^26^. Through this action, KA120 blocks the formation of the MAC3-dependent Nuclear Condensate (MDNC), an immune-activating biomolecular condensate. This averts aberrant immune activation that would otherwise trigger excessive defense responses and cell death in the absence of pathogens, protecting plants from autoimmune damage^26^.

Ribosome biogenesis (RiBi) is a fundamental, resource-intensive process that demands extensive nucleocytoplasmic coordination. In eukaryotes, this complex pathway begins with the nucleolar synthesis and processing of ribosomal RNA (rRNA), coupled with the nuclear import of ribosomal proteins. These components assemble into pre-40S and pre-60S particles that undergo stepwise maturation in the nucleolus, followed by being exported to the nucleoplasm and eventually to the cytoplasm for final maturation^34^. The nucleolus itself is a highly organized, phase-separated compartment in which rDNA, rRNA, and intrinsically disordered regions (IDRs) of scaffold proteins drive complex coacervation and establish an acidic pH gradient relative to the nucleoplasm^35,36^. Consequently, the multi-compartmental nature of RiBi depends not only on precise temporal and spatial coordination of multiple nuclear transport steps but also on the intricate regulation of protein phase separation and biomolecular condensate dynamics as pre-40S/60S particles continue to mature.

Here, we demonstrate that IMPORTIN-β 2 (IMB2) plays a critical and previously unrecognized role in RiBi by promoting the nucleolar-to-nucleoplasmic transition of pre-60S ribosomal particles. Proximity labeling proteomics identifies ribosomal proteins as major IMB2-associated substrates, and loss of IMB2 leads to nucleolar retention of pre-60S particles, defective large subunit assembly, and ribosome stalling at the start codon during the initiation-to-elongation transition. These defects lead to widespread translation suppression despite elevated transcription and trigger ribosome stress responses. Mechanistically, we show that IMB2 stabilizes the IDRs within the checkpoint assembly factor NUG2 on the pre-60S particle, likely altering its partitioning behavior between the nucleolus and nucleoplasm. We propose that IMB2 engages the NUG2 IDR to release the NUG2–pre-60S complex from the nucleolus and enable its entry into the nucleoplasm. Together, these findings reveal a non-canonical function for a plant karyopherin-β in directing subnuclear protein translocation as a critical regulatory node in ribosome biogenesis.

## Results

### Loss of IMB2 uncouples immune-related transcription upregulation and protein accumulation

Through systematic phenotypic screening of karyopherin-β mutants in Arabidopsis, we identified two independent *imb2* T-DNA insertion alleles that displayed similar phenotypes characterized by stunted growth and slightly pale leaves (Fig. 1a). This phenotype partially resembled that of previously described autoimmune mutants, including another karyopherin-β mutant *ka120*^26,37^ and the nucleoporin mutant *cpr5*^38^ (Fig. 1b).

**Fig. 1:**
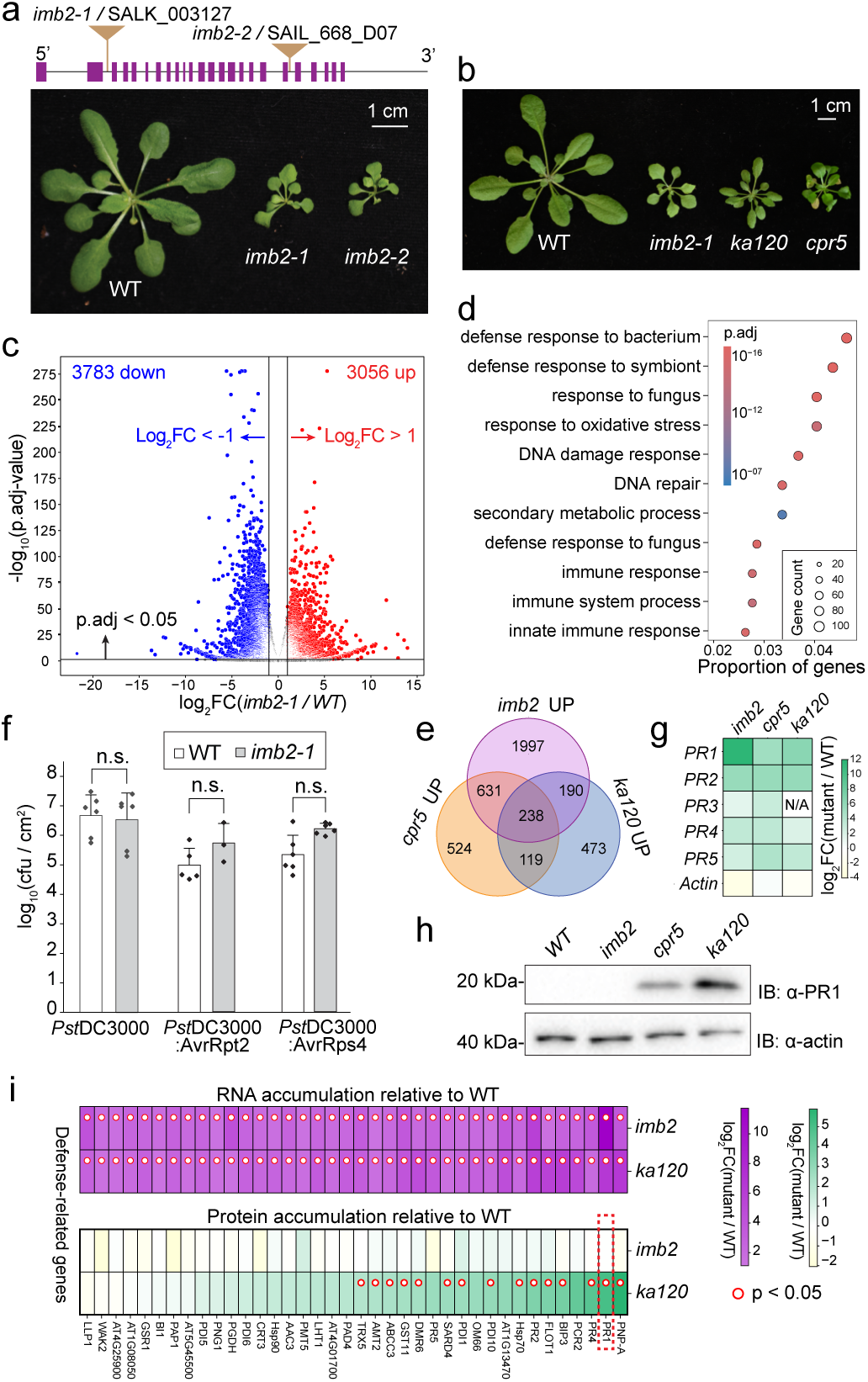
Loss of IMB2 uncouples immune-related gene transcription and protein accumulation. **a,** Four-week-old plants of WT, *imb2-1*, and *imb2-2* mutants. The gene structure of *AtIMB2* and the T-DNA insertion sites are shown atop the panel. **b,** Four-week-old plants of WT, *imb2-1*, *ka120*, and *cpr5* mutants. **c,** Volcano plot showing differentially expressed genes (DEGs) (p < 0.05 and fold change > 2) in the *imb2-1* mutant compared with WT determined by RNA-seq analysis (GSE311459). Red and blue dots display up- and downregulated DEGs, respectively. Four-week-old rosette leaves were sampled (n = 3 biological replicates). **d,** Gene Ontology (GO) analysis of *imb2*-dependent significantly upregulated DEGs. **e,** Venn diagram displaying the overlap between *imb2*-, *ka120*- (GSE147682), and *cpr5*-dependent (PRJNA737003) significantly upregulated DEGs. **f,** Growth of bacterial pathogen *Pst*DC3000 on WT and *imb2-1*. Bacterial growth was counted three days after infections. Data are represented as mean ± SD. Student’s t-tests were performed (n.s. is not significant). CFU, colony forming unit. **g,** Heatmap showing the expression of *PATHOGENESIS-RELATED* (*PR*) genes across *imb2*, *ka120*, and *cpr5* backgrounds relative to WT. Data were retrieved from RNA-seq experiments. **h,** Accumulation of PR1 protein in 4-week-old leaves across WT, *imb2*, *cpr5*, and *ka120*. Total protein extracts were immunoblotted with anti-PR1 and anti-Actin antibodies. Repeated three times with similar results. **i,** RNA and protein accumulation of selective defense-related DEGs in *imb2-1* and *ka120* mutant relative to WT. RNA levels were retrieved from RNA-seq data, and protein levels (peptide spectrum counts, PSM) were determined by label-free quantitative mass spectrometry analysis (n = 2 biological replicates, PXD071489).

To further understand the defect caused by *IMB2* loss-of-function, we performed RNA-seq analysis to characterize the mutant transcriptome (GSE311459). This analysis identified 6,962 differentially expressed genes (DEGs) in *imb2* compared to wild-type (WT) plants (fold-change > 2, p.adj < 0.05; Fig. 1c and Table S1). Consistent with our anticipation, Gene Ontology (GO) analysis revealed that upregulated DEGs in *imb2* were strongly enriched for genes involved in immune signaling and defense responses (Fig. 1d). These genes overlapped significantly with upregulated DEGs in *ka120* and *cpr5* autoimmune mutants, by 42% and 57%, respectively (Fig. 1e), and the overlapping genes are highly enriched in defense-related genes (Supplementary Fig. 1a).

Surprisingly, despite extensive upregulation of defense gene expression, *imb2* mutants often exhibit similar resistance or even more susceptibility (although not statistically significant) to the bacterial pathogen *Pseudomonas syringae* DC3000 compared to WT plants (Fig. 1f). This paradox led us to examine the protein level of a defense marker gene *PATHOGENESIS RELATED 1 (PR1*), which is markedly upregulated at the transcription level in all three autoimmune mutants. Strikingly, although transcript levels of multiple *PR* genes, including *PR1*, were elevated in the *imb2* mutant (Fig. 1g), PR1 protein was barely detectable in *imb2* and remained at levels similar to WT plants, in stark contrast to the high PR1 protein accumulation in *ka120* and *cpr5* plants (Fig. 1h and Supplementary Fig. 1b).

To assess this discrepancy more broadly, we conducted label-free quantitative mass spectrometry comparing the proteomes of WT, *imb2*, and *ka120* (Table S2, PXD071489). While defense-related proteins were abundantly accumulated in *ka120* compared to WT, their accumulation was severely impaired in *imb2,* despite comparable transcript upregulation (Fig. 1i). Moreover, combined transcriptome-proteome analysis revealed a clear linear relationship between changes in transcript levels and protein abundance for DEGs in *ka120*, whereas this trend is absent in *imb2* (Supplementary Fig. 1c).

### IMB2 associates with ribosomal proteins in vivo

The disconnect between transcript and protein abundance in *imb2* mutants indicates that IMB2 and/or its substrates regulate post-transcriptional processes essential for protein accumulation. To identify IMB2’s substrate candidates, we employed proximity labeling proteomics by fusing the promiscuous biotin ligase TurboID to the C-terminus of IMB2 (Fig. 2a). The *pIMB2::IMB2-TurboID* transgenic Arabidopsis line fully complemented the *imb2* mutant phenotype (Fig. 2b) and was subjected to proximity labeling using biotin treatment (Supplementary Fig. 2a). Biotinylated proteins were affinity purified with streptavidin-coated beads and analyzed by label-free quantitative mass spectrometry (PXD071595). This approach identified around ∼2,500 proteins, of which 135 were significantly enriched in biotin-treated IMB2-TurboID samples compared to biotin-treated WT control (fold-change > 2, p.adj < 0.1; Fig. 2C and Table S3).

**Fig. 2:**
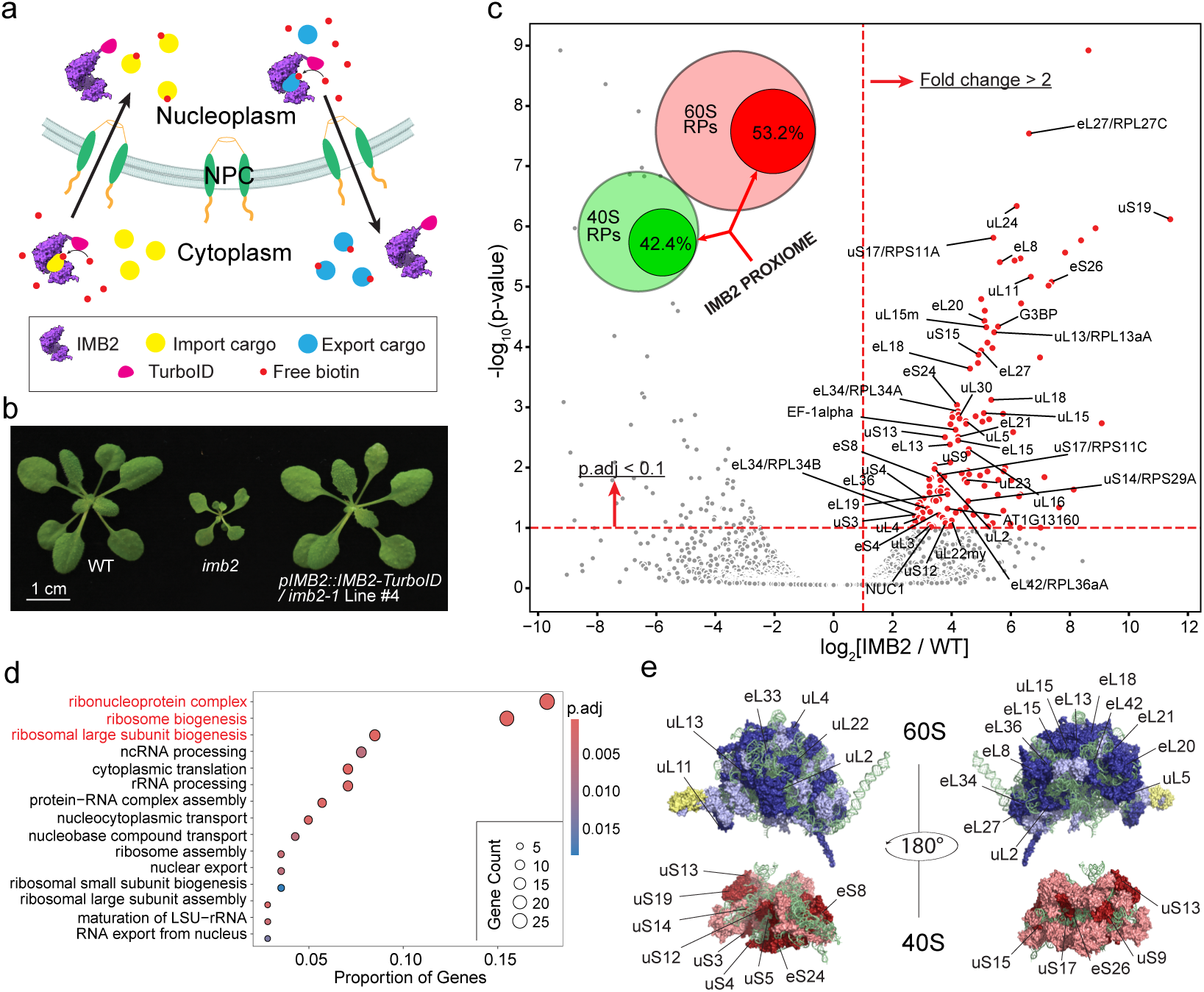
IMB2 associates with ribosomal proteins in vivo. **a,** Schematic diagram for the identification of IMB2-associated proteins (potential cargo) using TurboID-based proximity labeling. **b,** Complementation of the *imb2* mutant phenotype by recombinant *pIMB2::IMB2-TurboID* in stable transgenic Arabidopsis plants. Four-week-old plants are shown. **c,** Proxiome of IMB2 identified through proximity labeling proteomics (PXD071595). Biotin-treated WT serves as a control to exclude endogenous biotinylated proteins (n = 2 biological replicates). Proteins with fold-change ≥ 2, p.adj ≤ 0.1 (Empirical Bayes moderated t-tests with Benjamini-Hochberg multiple testing correction) are considered IMB2-specific prey and are labeled in red. Known ribosomal proteins and nucleolar proteins are labeled. Venn diagrams in the upper left corner display the percentage of total Arabidopsis 60S and 40S ribosomal proteins identified as part of the IMB2 proxiome. **d,** GO analysis of the IMB2 proxiome. **e,** Ribosomal proteins captured in IMB2’s proxiome mapped onto 60S and 40S subunits visualized by PyMOL.

Notably, ribosomal proteins (RPs) represented the most abundant class among significantly enriched proteins (Fig. 2c) and emerged as the top-enriched GO category of the IMB2 proxiome (Fig. 2d). Nearly half of all RPs were identified, including 53.2% of large subunit (60S) and 42.4% of small subunit (40S) RPs. These RPs appear to be distributed evenly across 40S and 60S subunits (Fig. 2e), suggesting that IMB2 may associate with ribosomal subunit complexes rather than selectively binding individual RPs.

To ensure that RPs enrichment was not a general artifact of proximity labeling using importin-βs as bait, we compared the IMB2 proxiome with that of KA120-TurboID (PXD040403), which was generated using identical experimental protocols^26^. When the KA120-TurboID sample was used as the control for IMB2 prey selection, RPs were still significantly and specifically enriched in IMB2-TurboID samples (Supplementary Fig. 2b). Comparative analysis using normalized proteomic data confirmed that RPs were exclusively probed by IMB2 but not KA120 (Supplementary Fig. 2c), supporting a specific association between IMB2 and ribosomal complexes.

### IMB2 is required for pre-60S ribosomal particle exit from the nucleolus

RiBi is a complex multi-compartmental process involving RP synthesis in the cytoplasm, RP import into the nucleus, ribosomal particle assembly in the nucleolus, particle maturation in the nucleoplasm, particle export from the nucleus, and final maturation steps in the cytoplasm^34^. Given the extensive nucleocytoplasmic transport required for RiBi and IMB2’s specific association with RPs, we initially hypothesized that IMB2 regulates RP nuclear transport, which would be consistent with its canonical role as a karyopherin-β protein.

To test this hypothesis, we generated stable transgenic lines expressing eGFP-tagged version of two 40S RPs (uS3 and eS26) and three 60S RPs (eL8, uL18, and eL20), driven by their native promoters in isogenic WT and *imb2* backgrounds. Remarkably, while these 60S RPs localized primarily to the cytoplasm in WT cells, they accumulated in large, prominent foci within *imb2* mutant cells (Fig. 3a). These foci were also detectable in WT cells but were markedly smaller. We hypothesized that these accumulation sites corresponded to nucleoli. To confirm this, we introduced FIB1-Cherry, an established nucleolar marker that localizes to the dense fibrillar center (DFC)^39,40^, into *peL8::eL8-eGFP* plants to generate double transgenic lines. eL8-eGFP indeed colocalized to the FIB1-containing nucleoli (Supplementary Fig. 3a) but excluding DFCs (Fig. 3b). This localization pattern is consistent with the accumulation of pre-60S particles in the nucleolar granular component^41^. Quantitative analysis confirmed that nucleoli in *imb2* mutants were significantly larger than WT in *peL8::eL8-eGFP* plants, likely due to the overaccumulation of immature pre-60S particles (Fig 3c and Supplementary Fig. 3b). Nucleolar accumulation of 60S RP was not observed in the *ka120* mutant (Supplementary Fig. 3c), suggesting this function is IMB2 specific. In line with the results obtained from *peL8::eL8-eGFP* transgenic lines, the label-free quantitative proteomics profiling revealed significant accumulation of factors involved in RiBi in the *imb2* mutant compared to WT (Fig. 3d), presumably as a feedback response to hyperaccumulation of pre-60S in the nucleolus. The two 40S RP markers tested did not show obvious nucleolar accumulation in *imb2* (Supplementary Fig. 3d), suggesting that the *imb2* mutation may specifically affect pre-60S particles.

**Fig. 3:**
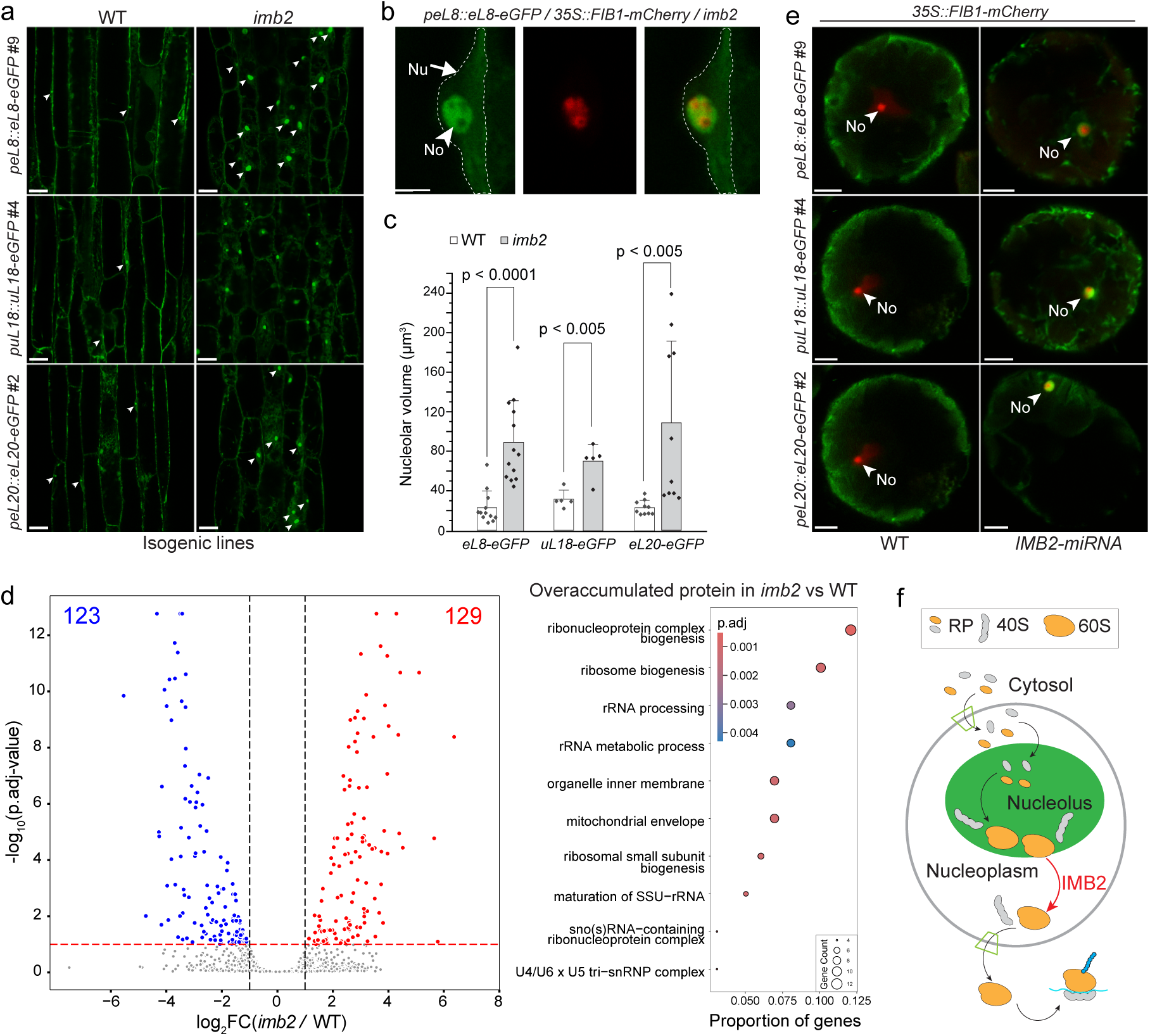
IMB2 is required for pre-60S ribosomal particle exit from the nucleolus. **a,** Fluorescence imaging of stably expressed large ribosomal proteins (eL8, uL18, and eL20) in hypocotyl cells of WT and *imb2* plants. Native promoter-driven eGFP-tagged constructs were transformed into *imb2* heterozygotes. Isogenic WT and *imb2* lines were used for imaging in the T2 segregating population. Arrowheads indicate nucleoli. Scale bars = 20 μm. **b,** Subcellular localization of eL8-eGFP and the nucleolar marker FIB1-mCherry that are stably expressed in hypocotyl cells of *imb2* mutant plants. Nu, nucleus (dashed outline). No, nucleolus. Scale bar = 5 μm. **c,** Measurements of nucleolar volume (μm^3^) of WT and *imb2* plants expressing native promoter-driven eL8-eGFP (WT, n = 12; *imb2*, n = 13), uL18-eGFP (WT, n = 5; *imb2*, n = 5), and eL20-eGFP (WT, n = 10; *imb2,* n = 10). Z-stacked images after deconvolution were used for quantification. **d,** Proteins that are differentially accumulated in the *imb2* mutant relative to WT. Label-free quantitative mass spectrometry was performed using *imb2* and WT plants (n = 2 biological replicates, PXD071489). GO enrichment analysis of over-accumulated proteins in *imb2* mutants is shown on the right. **e,** Subcellular localization of stably expressed eL8-eGFP, uL18-eGFP, and eL20-eGFP in WT protoplasts that are co-transformed with 35S promoter-driven *IMB2-miRNA* and *FIB1-mCherry*. Scale bars = 5 μm. **f,** Schematic diagram showing the process of ribosome biogenesis and the proposed step (red arrow) requiring IMB2 function. Ribosomal proteins are synthesized in the cytosol, imported into the nucleus, and assembled into pre-60S/pre-40S particles within the nucleolus. Subsequent nucleolar exit of pre-60S particles into the nucleoplasm, also known as nuclear maturation, are required for proper ribosome biogenesis. Deletion of *IMB2* disrupts nuclear maturation of pre-60S particles (red arrow), leading to pre-60S build up in the nucleolus.

To determine whether nucleolar stalling of pre-60S particles resulted directly from loss of IMB2 function or secondary effects due to growth and developmental defects, we performed transient *IMB2* knockdown in leaf protoplasts. Protoplasts prepared from *peL8::eL8-eGFP, puL18::uL18-eGFP,* and *peL20::eL20-eGFP* rosette leaves were transfected with *35S::FIB1-Cherry* as a marker along with a miRNA construct targeting *IMB2*. While control protoplasts displayed predominantly cytoplasmic RP localization, *IMB2-RNAi* protoplasts recapitulated both RP nucleolar accumulation and nucleolar enlargement (Fig. 3e), suggesting that pre-60S stalling is a direct consequence of IMB2 depletion rather than chronic growth perturbations. Western blot analysis showed that the steady-state protein levels for all tested 60S RPs were indistinguishable between WT and *imb2* (Supplementary Fig. 3e). This rules out abnormal RP synthesis as the cause of their nucleolar accumulation in *imb2* and instead points to a defect in large subunit maturation.

To assess the integrity of pre-rRNA processing within *imb2* nucleoli, we quantified pre-rRNA processing intermediates spanning the major endonuclease cleavage sites (Amplicons 1–7) using RT-qPCR, with abundance normalized to total rRNA using the 5.8S region as an internal control^42^ (Supplementary Fig. 3f). The 18S-containing pre-rRNA intermediates corresponding to the pre-40S pathway (Amplicons 1–3) were either undetectable or showed no significant differences between WT and *imb2*. In contrast, Amplicon 6, which spans the C2 cleavage site within internal transcribed spacer 2 (ITS2) and therefore reports on processing of the pre-60S rRNAs, exhibited a striking accumulation of over 70-fold in *imb2* relative to WT (Supplementary Fig. 3f). C2 cleavage represents a critical structural checkpoint that occurs during pre-60S transition from the nucleolus to the nucleoplasm^43–45^. The selective and pronounced accumulation of the C2-associated intermediate, together with the lack of comparable defects in pre-40S rRNA intermediates, is consistent with a preferential defect in pre-60S maturation in *imb2*.

The accumulation of pre-60S particles within *imb2* nucleoli argues against a role for IMB2 in mediating nuclear import of individual RPs before they are assembled. Given that ribosome maturation requires multiple nucleoplasmic processing steps following their exit from nucleoli, the exclusive retention of RPs in the nucleolus of *imb2* mutants also argues against a defect in nuclear export of entire ribosomal particles, which would be expected to cause RP accumulation in the nucleoplasm rather than the nucleolus. Thus, we hypothesize that IMB2 may facilitate the maturation and subsequent translocation of pre-60S particles from the nucleolus to the nucleoplasm, an intriguing but non-canonical role for a karyopherin-β (Fig. 3f).

### Loss of IMB2 causes ribosome stalling at start condons and impairs polysome assembly

If the pre-60S particle maturation indeed requires IMB2, we would expect that ribosome assembly is defective in *imb2* plants. To assess this globally, we performed polysome profiling using *peL8::eL8-eGFP* transgenic seedlings in both WT and *imb2* backgrounds. Simultaneous monitoring of eGFP fluorescence and RNA absorbance enabled profiling of both eL8-eGFP-specific signals and overall ribosomal abundance. These profiles revealed clear peaks corresponding to 40S, 60S, and 80S particles in both genotypes, suggesting that ribosome subunit formation and monosome assembly can occur in the absence of IMB2. However, the 60S peaks were consistently reduced in *imb2* compared to WT, and most strikingly, peaks representing polysomes, which indicate translational capacity, were diminished and poorly resolved in *imb2* mutants (Fig. 4a and Supplementary Fig. 4a). This trend is robust and reproducible also in *puL18::uL18-eGFP* transgenic seedlings (Supplementary Fig. 4b).

**Fig. 4:**
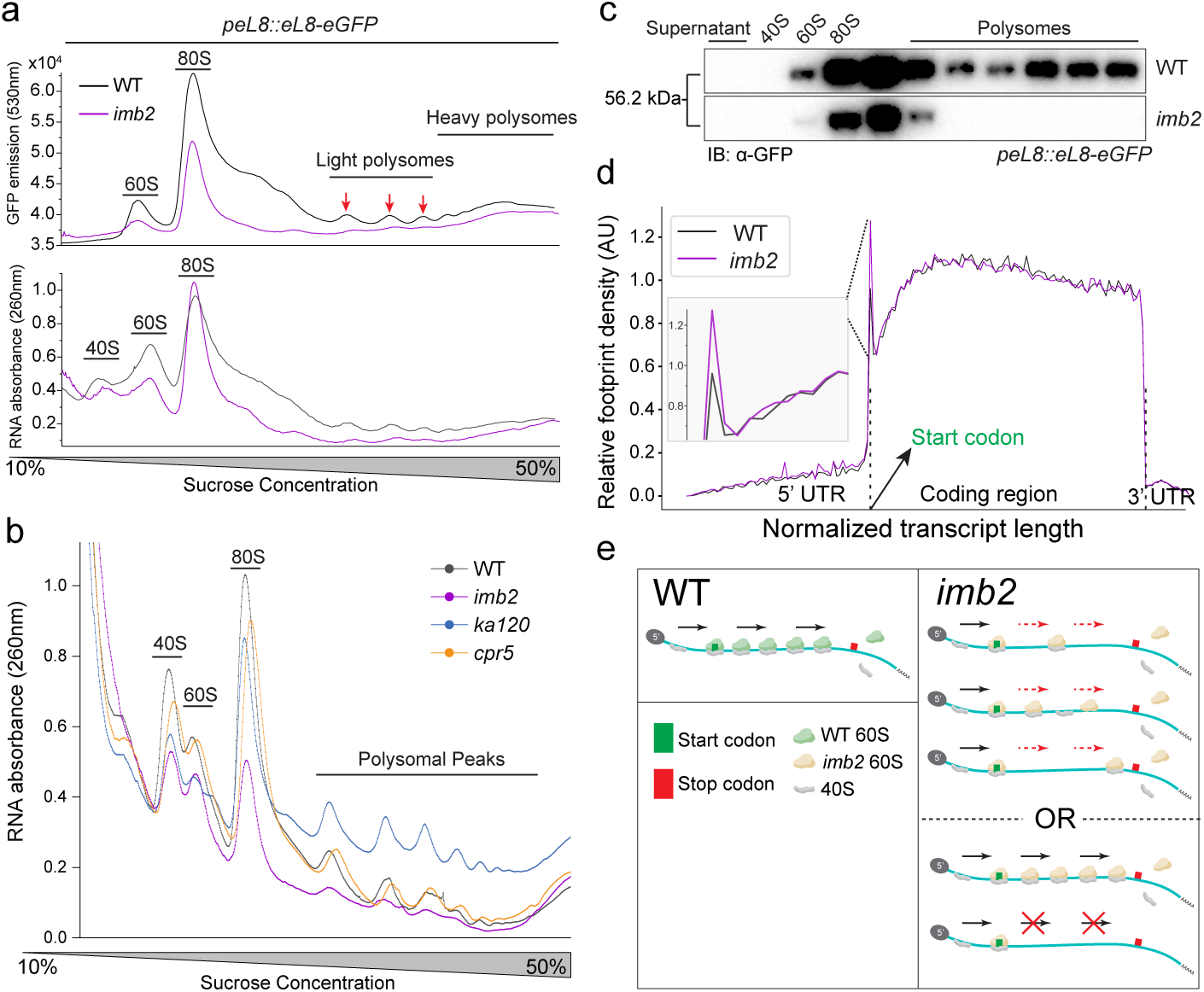
Loss of IMB2 impairs polysome assembly and cause ribosome stalling at start codons. **a,** Sucrose density gradient-based polysome profiling analysis using *peL8::eL8-eGFP* transgenic seedlings in WT and *imb2* background. RNA absorbance (260 nm) and GFP emission (530 nm) were monitored continuously. 40S, 60S, 80S, and polysome peaks are marked. **b,** Polysome profiling analysis using WT, *imb2*, *cpr5*, and *ka120* seedlings. **c,** Western blot analysis of eL8-eGFP using polysome profile fractions from a. **d,** Metagene analysis of Ribo-seq footprint coverage across normalized transcript length in 4-week-old WT and *imb2* plants (GSE310544). A pronounced accumulation of ribosome footprint density is observed at the start codon in *imb2* relative to WT, indicating a substantial bottleneck during the initiation-to-elongation transition. AU, arbitrary units. **e,** Schematic diagram of proposed translational defects in *imb2*. In WT, 40S scanning of 5’ UTRs is followed by 60S docking and monosome assembly at the start codon. Multiple ribosomes assemble on mRNA, forming polysomes to drive efficient translation. In *imb2*, however, the stall of 80S ribosomes at the start codon leads to either impaired polysome formation and a global reduction in ribosomal elongation rates or complete abolishment of polysomes assembly on selective transcripts (see Discussion).

To confirm that polysome assembly defects were not secondary consequences of growth impairment or autoimmune activation, we included *ka120* and *cpr5* mutants in the polysome profiling analysis. Despite exhibiting similar stunted growth and autoimmune phenotypes, only *imb2* mutants showed polysome assembly defects, even when higher sample amounts were loaded to compensate for reduced ribosome abundance (Fig. 4b)

Consistent with these results, western blot analysis of eL8-eGFP and uL18-eGFP distribution across ribosome fractions revealed that eL8 and uL18 were nearly absent from most polysome fractions, especially heavy polysomes, in *imb2* mutants compared to WT (Fig. 4c and Supplementary Fig. 4c). However, they were detected in the 80S peaks, indicating that some pre-60S particles do escape from the *imb2* nucleolus, and their nuclear export and subsequent assembly into mature ribosomes can proceed in the mutant. These results are consistent with our earlier conclusion that IMB2 does not directly affect the nuclear import or export of ribosomal proteins or ribosomal particles. More importantly, they reflect a critical defect in the quality or maturation of pre-60S particles in the *imb2* mutant, suggesting that even though some pre-60S particles can assemble into 60S and 80S complexes, the resulting ribosomes exhibit defective polysome assembly on mRNA transcripts.

To directly assess whether the translation kinetics are altered in *imb2,* we performed ribosome profiling (Ribo-seq) on 4-week-old WT and *imb2* plants (GSE310544). Metagene analysis of ribosome footprint coverage across normalized transcript length revealed a pronounced accumulation of ribosome footprint density at the start codon in *imb2* relative to WT (Fig. 4d), providing transcriptome-wide evidence that ribosomes in *imb2* experience a substantial bottleneck during the initiation-to-elongation transition. Even though translation in *imb2* may occur predominantly through individual ribosomes rather than polysomes on transcripts, relative footprint coverage across the transcript body was overall comparable between WT and *imb2* downstream of the start site. We think the overall transcript-body coverage does not necessarily indicate normal translational processivity at the level of individual mRNAs, because metagene analysis aggregates ribosome footprints across a heterogeneous population of transcripts, and therefore ribosomes occupying different positions on different mRNA molecules can collectively generate apparently continuous footprint coverage across the transcript body, even when translation is inefficient or incomplete on individual transcripts. We further speculate that a subset of transcripts may undergo more severe or complete translational disruption in *imb2* (Fig. 4e).

Together, these findings suggest that defective pre-60S particles in *imb2* mutants likely compromises the transition from translation initiation to productive elongation and impairs polysome assembly on mRNAs.

### Loss of IMB2 impairs translation efficiency and triggers the ribosome stress responses

Defective polysome assembly and ribosome stalling at the start codon predict altered translation efficiency (TE). We therefore measured TE for *PR1* and *PR5*, which are among the most transcriptionally upregulated genes in *imb2* using RT-qPCR, calculated as the fold-enrichment of polysome-associated mRNA relative to total mRNA. This analysis revealed distinct patterns between *imb2* and other autoimmune mutants (Fig. 5a). Both *ka120* and *cpr5* showed increased TE for *PR* genes compared to WT, consistent with previous reports that the TE of defense genes can be enhanced during immune activation^46,47^. In contrast, the TE of *PR1* and *PR5* in *imb2* was either comparable to or significantly lower than WT, indicating an impaired capacity for translational upregulation. This defect aligns with the observed ribosome stalling and inefficiency in polysome formation, disproportionately affecting protein accumulation of genes undergoing large-scale transcriptional induction (Fig, 1i).

**Fig. 5:**
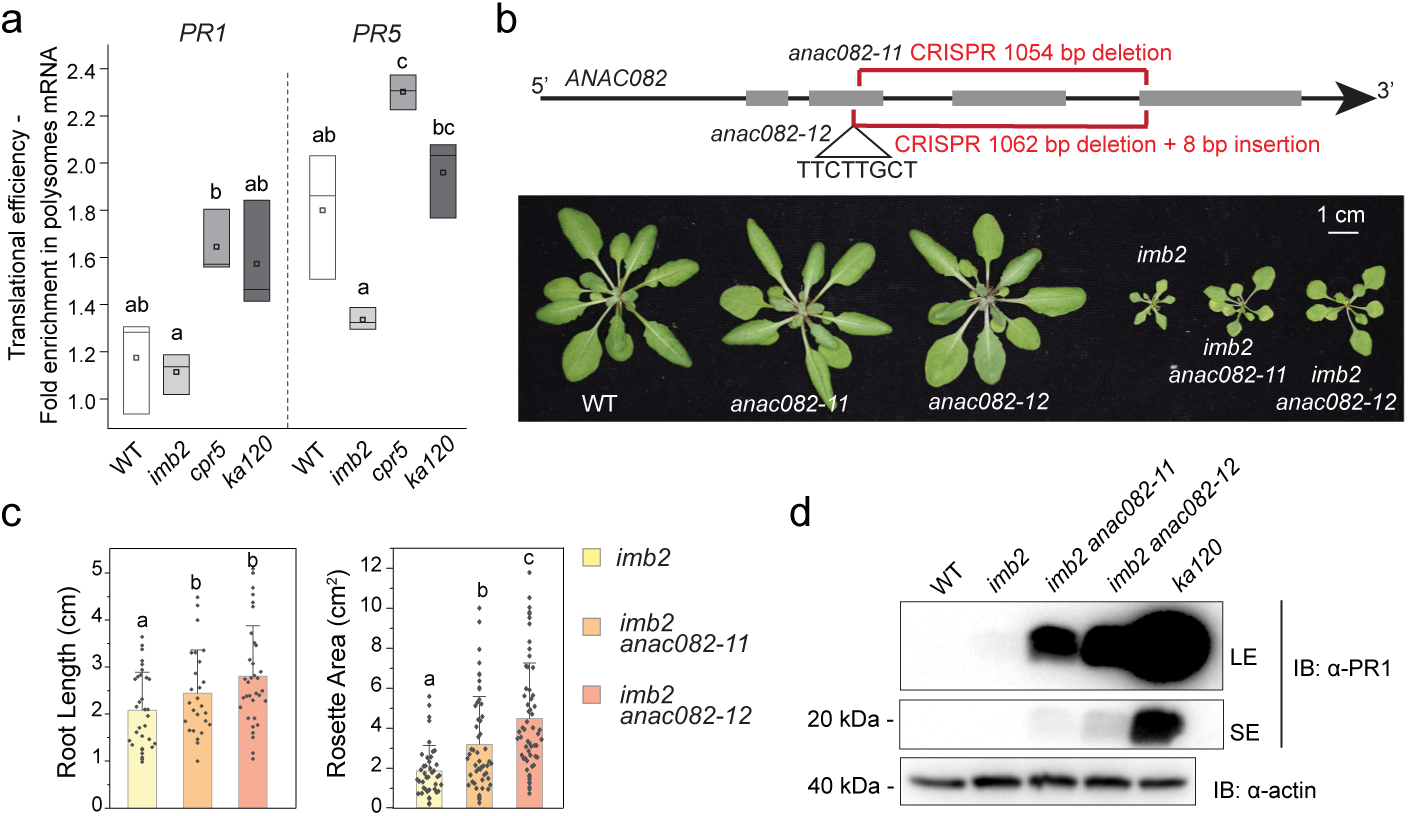
Loss of IMB2 impairs translation efficiency and triggers ribosome stress responses. **a,** Measurement of translational efficiency (TE) of *PR1* and *PR5* via RT-qPCR in WT, *imb2*, *cpr5*, and *ka120* seedlings. TE is the fold-enrichment of mRNA extracted from polysome profiling fractions relative to the total mRNA, measured by RT-qPCR. **b,** Rosettes of 4-week-old plants of the indicated genetic background. The gene structure of *ANAC082* with sites of CRISPR/Cas9-generated mutations is shown on the top. **c,** Measurements of root lengths and rosette areas of 2-week-old seedlings. Data are shown as mean ± SD. Statistical analysis was performed using one-way ANOVA followed by Tukey’s multiple comparison tests (p < 0.05). Letters above the plots indicate statistically different groups. **d,** Western blot analysis of PR1 protein levels across WT, *imb2*, and two independent *imb2 anac082* double mutant lines. SE/LE, short/long exposure. Actin was used as a loading control.

Ribosome function is tightly monitored by cellular quality control mechanisms. In animal cells, p53 coordinates ribosome stress responses triggered by defective RiBi^48,49^. In Arabidopsis, a similar function has been attributed to the transcription factor NAC DOMAIN-CONTAINING PROTEIN 82 (ANAC082), whose mutation can suppress developmental defects in several RiBi mutants^50^. We hypothesized that if ribosome dysfunction indeed underlies the *imb2* phenotype, ANAC082-dependent ribosome stress responses would contribute to its manifestation. To test this hypothesis, we generated two *anac082* loss-of-function alleles in the *imb2* background using CRISPR-Cas9. We found that loss of *ANAC082* partially rescued the dwarf phenotype of *imb2* in both lines (Fig. 5b,c), demonstrating that ribosome stress responses are indeed activated in *imb2* mutants.

Notably, PR1 protein levels in *imb2 anac082* double mutants were substantially higher than in *imb2* single mutants, although still much lower than in *ka120* (Fig. 5d). This partial restoration is consistent with the partial rescue phenotype and supports that ANAC082 acts downstream of RiBi defects to activate ribosome stress responses in the *imb2* mutant^50^.

### IMB2 interacts with ribosome biogenesis factors at the nucleolus-nucleoplasm interface

Next, we sought to understand how IMB2 regulates the maturation and subsequent translocation of pre-60S from the nucleolus to the nucleoplasm. Based on the proximity labeling results, we initially hypothesized that IMB2 might directly interact with 60S RPs to facilitate their translocation. However, yeast-two-hybrid and bimolecular fluorescence complementation (BiFC) analyses between IMB2 and 60S RPs, including uL18 and eL8, revealed no robust interactions (Supplementary Fig. 5a). Although this screen was not exhaustive, the negative results prompted us to consider alternative hypotheses. Nucleolar 60S biogenesis proceeds through eight sequential pre-60S intermediate states^51^, with each transition requiring specific ribosome biogenesis factors (RBFs) that mediate irreversible structural rearrangements essential for forming the functional centers of the 60S subunit. In yeast, disruption of RBF function has been reported to lead to nucleolar accumulation of RPs^52,53^.

To search for potential interactions between IMB2 and RBFs, we performed *in silico* protein-protein interaction predictions with Colabfold-Multimer using IMB2 and 43 Arabidopsis RBFs^54,55^. Several RBFs showed high-confidence predictions for binding with IMB2, including NUG2 (Fig. 6a and Table S4). In yeast and humans, the NUG2 homolog Nog2 associates with the final nucleolar pre-60S intermediate and mediates rotation of the 5S rRNA and subsequent exit of the pre-60S particle from the nucleolus to the nucleoplasm, a process termed nuclear maturation^51^. Nog2’s association with pre-60S particles is regulated by its GTPase cycle: the protein engages with pre-60S in a GTP-bound state in the nucleolus and releases it following GTP hydrolysis in the nucleoplasm^52,53,56,57^. However, it is not clear how Nog2 and its associated pre-60S are translocated from the nucleolus to nucleoplasm. Yeast and *Drosophila Δnog2* mutants exhibit nucleolar buildup of pre-60S particles, closely resembling the phenotype observed in *imb2* plants^52,53,58^.

**Fig. 6:**
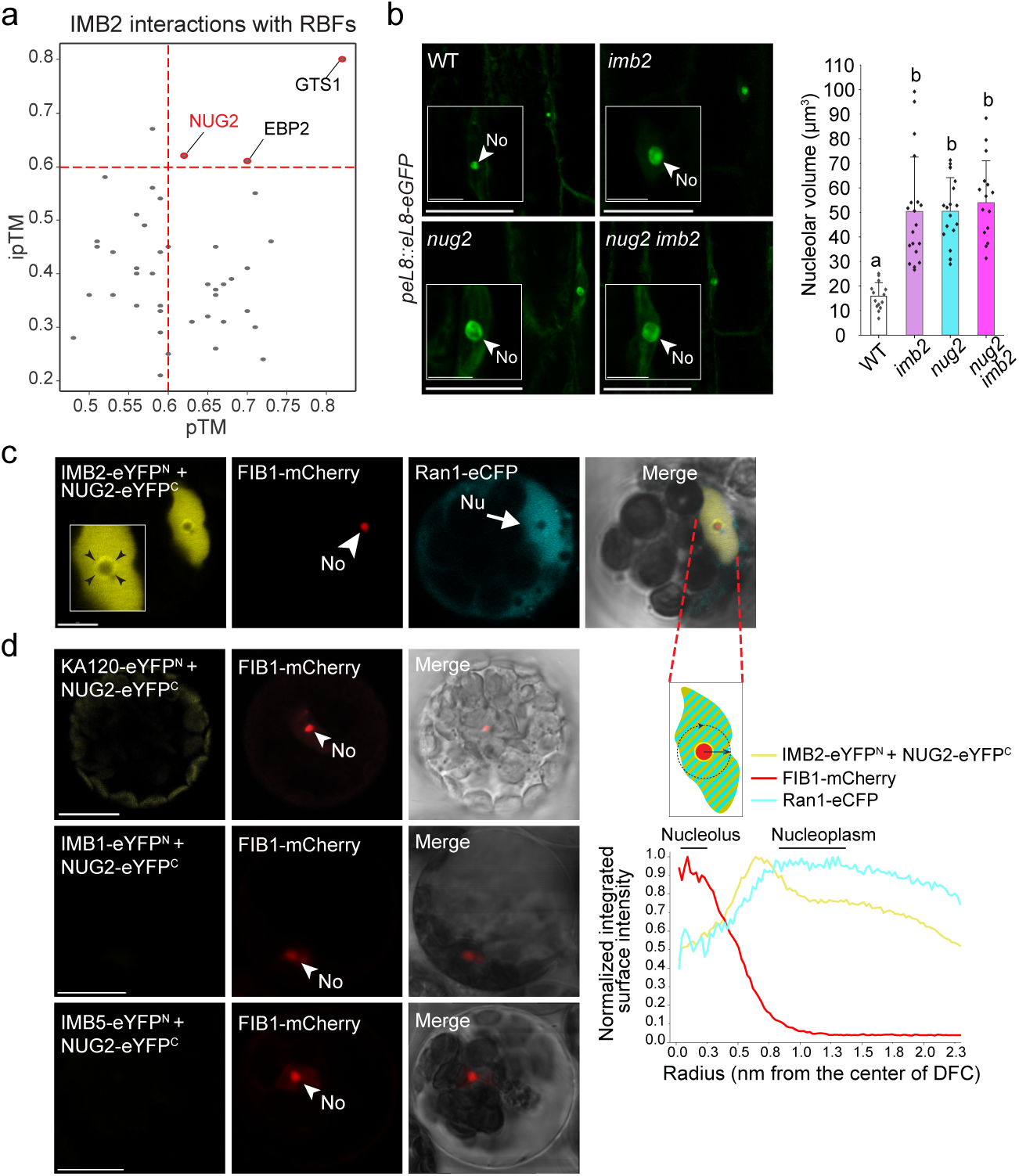
IMB2 interacts with ribosome biogenesis factors at the nucleolus-nucleoplasm interface. **a,** AlphaFold-Multimer predictions of IMB2 interactions with 43 Arabidopsis ribosomal biogenesis factors (RBFs). The cutoffs for predicted template modeling (pTM) scores and interface predicted template modeling (ipTM) scores are both 0.6. **b,** Subcellular localization of eL8-eGFP in the hypocotyl of WT, *imb2*, *nug2*, and *nug2 imb2* seedlings in the isogenic *peL8:eL8-eGFP* background. Measurements of nucleolar volume (μm^3^) of z-stacked images after deconvolution are shown to the right using the same microscope settings (WT, n = 14; *imb2*, n = 19; *nug2* = 19; *nug2 imb2*, n = 16). Scale bars = 50 µm. Inset scale bars = 10 µm. Statistical analysis was performed using one-way ANOVA followed by Tukey’s multiple comparison tests (p < 0.05). Letters above the plots indicate statistically different groups. No, nucleolus. **c**, **d**, BiFC assay for the interactions between NUG2-eYFP^C^ and IMB2-eYFP^N^ (c) or KA120/IMB1/IMB5-eYFP^N^ (d). Indicated constructs were transiently co-expressed in WT Arabidopsis protoplasts. FIB1-mCherry and Ran1-eCFP are coexpressed as nucleolar and nucleocytoplasmic markers, respectively. Measurements of normalized integrated intensity radially distributed from the center of the nucleolus in c (see diagram) are shown on the right. Scale bars = 5 µm (c) and 15 µm (d).

We began to investigate NUG2 by crossing the *peL8::eL8-eGFP* line with a *nug2* T-DNA insertion mutant. Consistent with the yeast phenotype, loss of *NUG2* in plants led to nucleolar accumulation of pre-60S particles (Fig. 6b). This result was corroborated by transient overexpression of NUG2-eGFP, which increased nucleolar size in tobacco epidermal cells, indicating that anomalous NUG2 levels create bottlenecks in the stepwise maturation of 60S particles (Supplementary Fig. 5b). We next hypothesized that IMB2 and NUG2 function in the same pathway regulating pre-60S maturation. To test this, we generated *imb2 nug2* double mutant plants in the isogenic *peL8::eL8-eGFP* background. Nucleolar volume in the double mutant was not significantly greater than in either single mutant, suggesting that both genes act in a common pathway regulating pre-60S nuclear maturation (Fig. 6b).

To determine whether and where IMB2 and NUG2 physically associate *in vivo*, we employed BiFC assays. In Arabidopsis protoplasts coexpressing NUG2 and uL18, strong complemented fluorescence was detected within the nucleolus surrounding DFCs, consistent with NUG2’s role as an RBF that binds pre-60S particles (Supplementary Fig. 5c)^59^. In comparison, coexpression of IMB2 and NUG2 yielded a distinct BiFC signal in the nucleus, diffusely distributed but highly enriched at the nucleolus–nucleoplasm boundary, forming a characteristic halo-like pattern (Fig. 6c). This pattern suggests that IMB2 and NUG2 interact mainly at the nucleolus–nucleoplasm interface, where it may engage in the last step of the pre-60S maturation. Interaction between IMB2 and NUG2 was independently confirmed by coimmunoprecipitation assay (Supplementary Fig. 5d). To evaluate the selectivity of this interaction, we tested NUG2 against additional karyopherin-β family members by BiFC. In contrast to the positive interaction observed with IMB2 (Fig. 6c), no BiFC signal was detected for either KA120, IMB1, or IMB5 (Fig. 6d). These results demonstrate that NUG2 binding is selective for IMB2 rather than a general property shared across karyopherin-β family proteins.

### IMB2 facilitates nucleolar exit of NUG2 through IDR binding

To strengthen evidence for the physical interaction between IMB2 and NUG2, we modeled the NUG2-IMB2 protein interaction using AlphaFold3^60^ (Fig. 7a). The predicted structure revealed that IMB2’s solenoid fold engages the GTPase domain of NUG2 on one side, with the other side cradling NUG2’s N- and C-terminal regions, segments that are otherwise predicted to be intrinsically disordered in the absence of IMB2 (Supplementary Fig. 5e). There are extensive contacts underlying the interaction surface between the two proteins (Fig. 7A), suggesting a robust interaction.

**Fig. 7:**
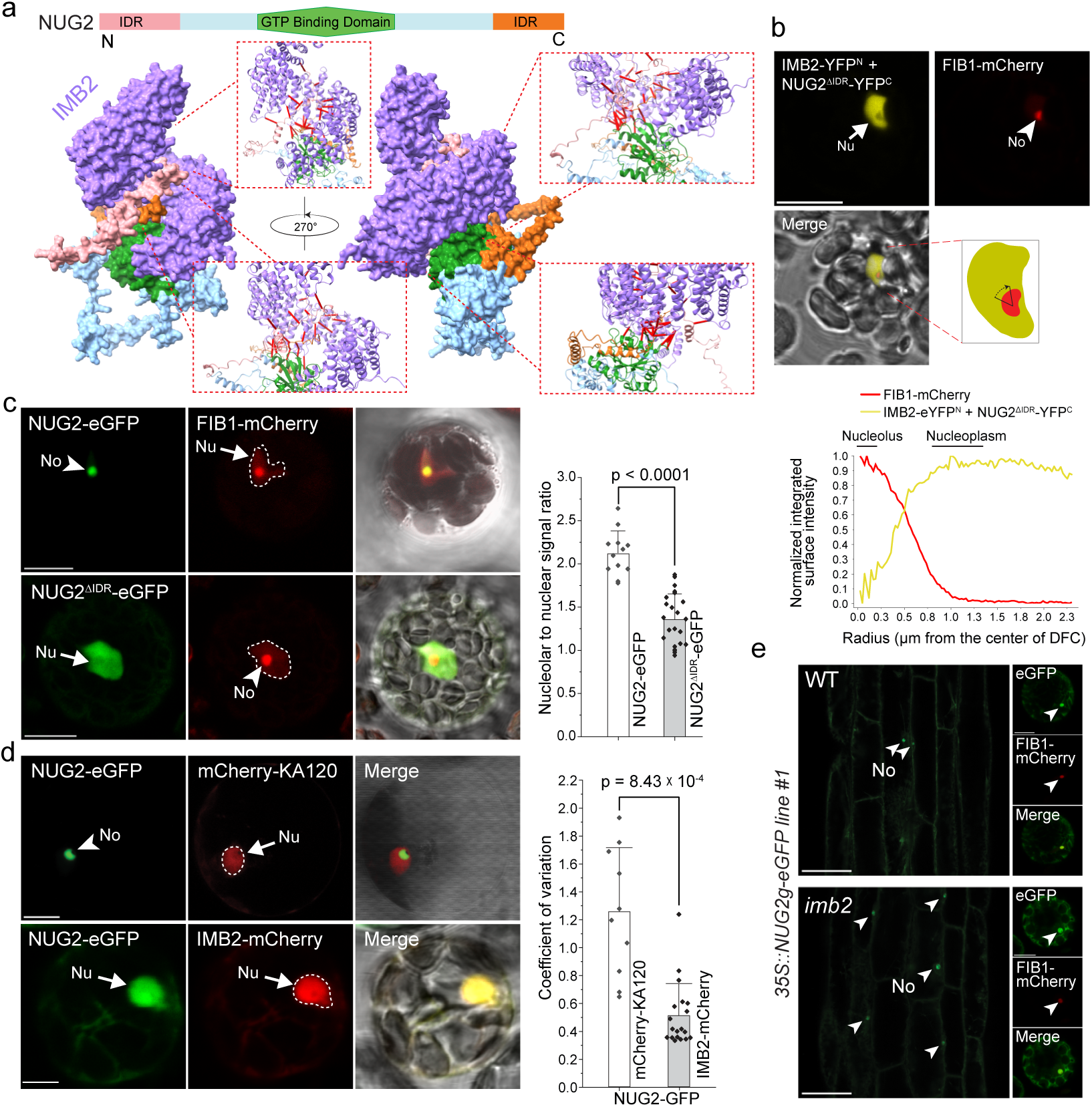
IMB2 facilitates nucleolar exit of NUG2 through IDR binding. **a,** The predicted AlphaFold3 structure of the IMB2-NUG2 Complex. The model shows the interaction between the IMB2 protein (purple) and the NUG2 protein, which contains an N-terminal intrinsically disordered region (IDR, light pink), a GTP Binding Domain (green), and a second IDR (orange). Auxiliary panels, indicated by dashed red boxes, highlight predicted interaction sites (red bonds) between IMB2 and distinct NUG2 domains. A schematic of the NUG2 domain structure is shown above the complex. **b,** BiFC assay showing interaction between IMB2-eYFP^N^ and truncated NUG2^ΔIDR^-eYFP^C^ (NUG2 100-492 aa). FIB1-mCherry was used as a nucleolar marker. Measurements of normalized integrated intensity radially distributed from the center of the nucleolus are shown on the right. Scale bar = 10 µm. **c,** Subcellular localization of NUG2-eGFP and NUG2^ΔIDR^-eGFP. Measurements of the ratio of nucleolar to nucleoplasmic eGFP signal are shown on the right (NUG2-eGFP, n = 12; NUG2^ΔIDR^-eGFP, n = 23). Scale bars = 10 µm. **d,** Subcellular localization of NUG2-eGFP when coexpressed with mCherry-KA120 or IMB2-mCherry. Coefficients of variation, defined as the standard deviation of the eGFP signal intensity divided by its mean, reflecting the degree of signal concentration, are shown on the right. (NUG2+KA120, n = 10; NUG2+IMB2, n = 20). Scale bars = 10 µm. **e,** Subcellular localization of NUG2-eGFP in protoplasts isolated from *35S::NUG2g-eGFP* transgenic plants in WT and *imb2* backgrounds. FIB1-mCherry was transiently expressed as a nucleolar marker. Scale bars = 50 µm. Statistical analysis was performed using Student’s T-test. Nu, nucleus (dashed outline, arrow). No, nucleolus (arrowheads).

Because intrinsically disordered regions (IDRs) are important modulars for protein-protein interactions, we assessed whether these NUG2 IDRs are required for IMB2-NUG2 association. To this end, we generated a NUG2^ΔIDR^ construct lacking both termini. NUG2^ΔIDR^ still interacted with IMB2 in the nucleus in BiFC assays, suggesting that NUG2’s GTPase domain is sufficient for interaction with IMB2 (Fig. 7b). However, the BiFC signal from the NUG2^ΔIDR^-IMB2 pair lost its enrichment at the nucleolar periphery, suggesting that NUG2’s IDRs contribute specifically to its engagement with IMB2 at the nucleolus–nucleoplasm interface. These results imply that while the GTPase domain mediates direct binding, the IDRs can spatially define the interaction.

Consistent with this model, expression of NUG2^ΔIDR^ in protoplasts resulted in exclusive nucleoplasmic localization, in contrast to the nucleolar localization of the full-length NUG2 (Fig. 7c). This finding indicates that NUG2’s IDR is essential for nucleolar association, likely through its incorporation into the phase-separated, nucleolar granular component. Given that importin-β proteins have been reported to act as noncanonical chaperones that dissolve phase-separated protein condensates in both plants and animals^26–28,31^, we hypothesized that NUG2’s IDR mediates its dynamic partitioning between the nucleolus and nucleoplasm by modulating its interaction with IMB2.

To test this hypothesis, we coexpressed NUG2-eGFP with either mCherry-IMB2 or mCherry-KA120. Whereas NUG2 localized predominantly to the nucleolus upon KA120 coexpression, it redistributed throughout the nucleus in the presence of excessive IMB2 (Fig. 7d). These observations strongly support a direct role for IMB2 in promoting NUG2 separation from the nucleolus into the nucleoplasm, likely by disengaging NUG2 protein from the nucleolar granular component through occupying its IDRs. Importantly, IMB2 likely acts on the pre-60S–bound form of NUG2, as NUG2 dissociates from pre-60S particles after GTP hydrolysis in the nucleoplasm, and its binding to pre-60S intermediates in the nucleolus is independent of IMB2 (Supplementary Fig. 5c). Furthermore, eGFP-tagged NUG2 localizes normally to the nucleolus in stable transgenic *imb2* plants, excluding the possibility that NUG2 serves as a cargo of IMB2 in nuclear transport (Fig. 7e).

## Discussion

Our study supports a model in which IMB2 physically associates with the ribosome biogenesis factor NUG2 to facilitate nuclear maturation of pre-60S particles. We propose that NUG2 initially associates with the pre-60S particle within the nucleolus prior to IMB2 engagement. The IDRs of NUG2 may promote its partitioning into the nucleolar granular component, thus retaining it within the nucleolus. IMB2 engages NUG2 at the nucleolar-to-nuclear boundary, possibly through initial recognition of NUG2’s GTPase domain. Subsequent binding to NUG2’s IDRs via extensive interactions alters its nucleolar partitioning behavior and promotes its dissociation from the nucleolus, leading to translocation of the NUG2-pre-60S complex into the nucleoplasm to complete pre-60S nuclear maturation (Fig. 8). Loss of IMB2 effectively traps NUG2-bound pre-60S particles within the nucleolus. Impaired nuclear maturation creates a processing bottleneck that results in nucleolar enlargement. This disruption compromises downstream ribosome biogenesis and severely limits the cytoplasmic pool of functional 80S ribosomes. Consequently, polysome formation is reduced and global translation is suppressed in *imb2* mutants.

**Fig. 8:**
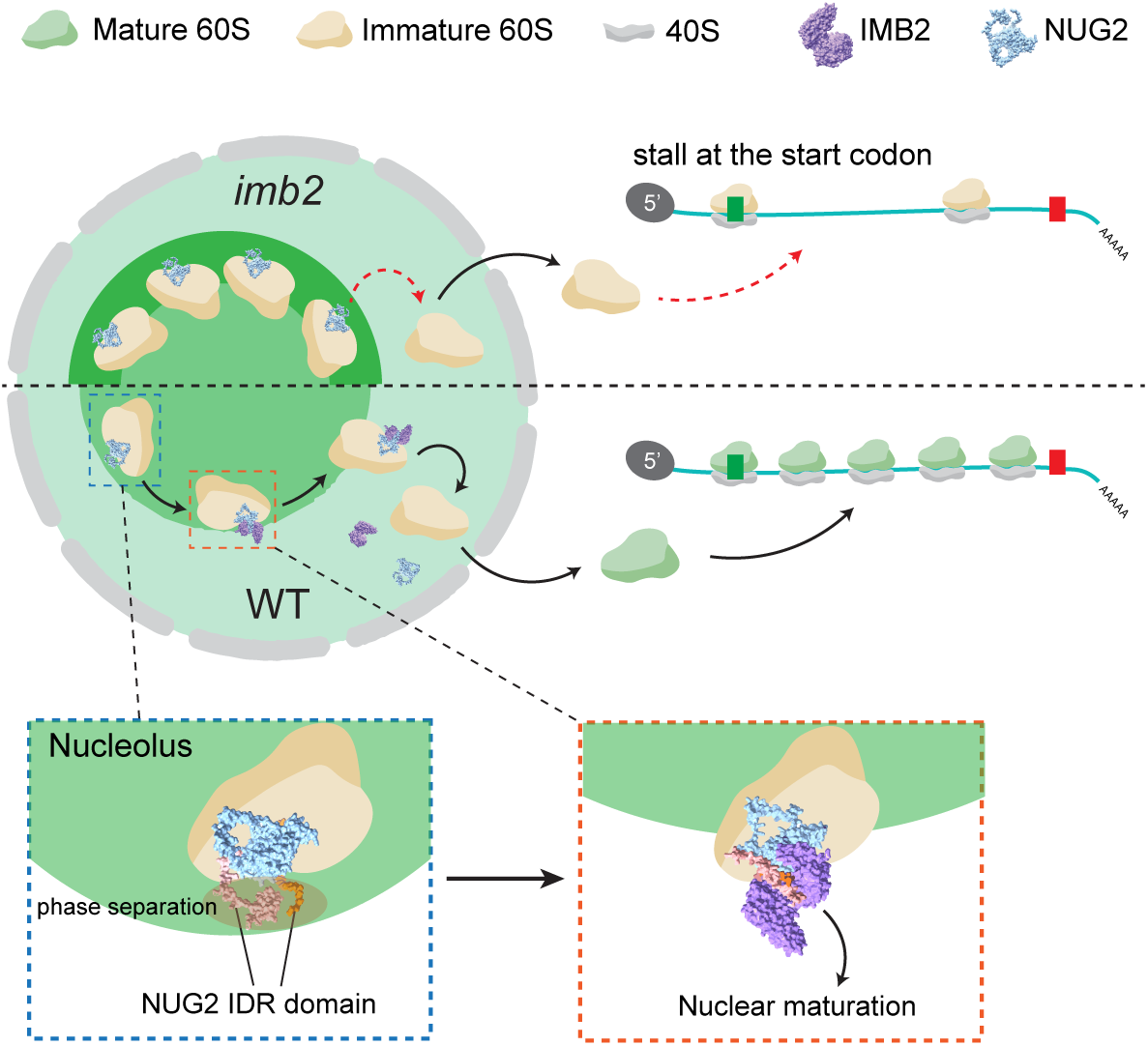
Model for the role of IMB2 in large ribosomal subunit biogenesis. In WT (bottom half of the cell), pre-60S particles enter the final nucleolar stage of RiBi, where they associate NUG2 before translocating out of the nucleolus for nuclear maturation. The IDRs at both termini of *NUG2* promote its partitioning into the nucleolar granular component (blue inset), favoring the retention of the pre-60S particle within the nucleolus. At the nucleolar-nuclear interface, IMB2 gains access to NUG2 and sequesters its IDRs, stabilizing them within its HEAT-repeat solenoid (orange inset). This interaction alters NUG2’s nucleolar partitioning behavior, allowing the NUG2-pre-60S complex to exit the nucleolus and complete nuclear maturation. Mature 60S subunits are then exported to the cytoplasm, where they engage in efficient translation. In the absence of IMB2 (top half of the cell), NUG2-containing pre-60S particles remain phase-separated and accumulate in the nucleolus, causing nucleolar swelling. Excess immature subunits eventually leak into the nucleoplasm and are exported to the cytoplasm. These “escaped” immature 60S subunits are compositionally compromised and functionally defective: although they can associate with mRNA, they frequently stall at the start codon, resulting in reduced translation.

It is worth noting that proximity-labeling proteomics using IMB2 as the bait also identified a substantial number of pre-40S ribosomal proteins. However, our genetic, biochemical, and imaging analyses collectively support a specific role for IMB2 in pre-60S maturation rather than in pre-40S biogenesis. Proximity labeling captures proteins within a limited spatial range of the bait (typically ∼10–20 nm), and at the nucleoplasmic exit interface, pre-40S and pre-60S assembly intermediates can occupy the same densely populated subcellular compartments during their maturation and transit. Thus, the detection of pre-40S ribosomal proteins is more likely to reflect spatial proximity and vicinal labeling as pre-40S particles transit these crowded compartments.

It is important to note that the loss of IMB2 does not completely abolish ribosome biogenesis, an outcome that would likely be fatal, suggesting that a subset of NUG2-pre-60S particles can escape from the nucleolus even without IMB2. Indeed, polysome profiling of *peL8::eL8-eGFP* lines revealed eGFP signal associated with monosome and some potential light polysome fractions in *imb2* mutants, albeit at reduced levels. We hypothesize that the pre-60S buildup in the nucleolus of *imb2* increases the chance of its premature, spontaneous dissociation with NUG2. Given that the NUG2 yeast homolog blocks pre-60S export during nucleoplasmic maturation steps^52,56,57^, premature NUG2 dissociation may cause these particles to bypass critical maturation steps that normally precede pre-60S nuclear export. This results in a cytoplasmic pool of immature and structurally compromised 60S subunits that contribute to the observed translation defects. Premature nucleolar escape may also alter 60S composition, including sub-stoichiometric incorporation of core ribosomal proteins such as eL8. We propose that without the chaperoning action of IMB2, some pre-60S particles are forced to shed constituent proteins to escape nucleolar retention, yielding large subunits with impaired structural integrity and translational capacity. Variable ribosomal protein incorporation due to premature nucleolar escape could also generate a heterogeneous population of 80S ribosomes with differing translational capacities in the *imb2* mutant.

Our data indicate that while *imb2* 80S ribosomes exhibit stalling, translation is not completely abolished. We propose a global reduction in ribosomal elongation rates occurs in the *imb2* mutant, resulting in a pervasive slowing of translation across the entire population of mRNAs. Translation of a subpopulation of transcripts may fail entirely (Fig. 4e). It is plausible that transcript-specific features determine sensitivity to translational defects. Established determinants, including 5′ and 3′ UTR length, RNA secondary structure, sequence motifs, and codon usage bias, strongly influence initiation and elongation efficiency^61–66^. Such variability could explain why transcripts such as *PR1* showed markedly reduced translational efficiency, whereas housekeeping transcripts such as *Actin* remained relatively unaffected in *imb2*.

We showed that the *imb2* phenotype can be partially rescued by loss of ANAC082, a transcription factor that responds to RiBi defects and activates a transcriptional program with negative developmental consequences^50^. This genetic evidence supports the idea that ribosomal defects in *imb2* mutants trigger a downstream ribosomal stress response through ANAC082. Consistent with this, our analysis of PR1 accumulation in *imb2 anac082* double mutants revealed that PR1 levels are partially restored by *ANAC082* loss-of-function. This presents an intriguing model for how ANAC082 executes the ribosomal stress response: by partially dampening the global translation. In this view, when plants experience perturbations to RiBi, they may activate a temporary, ANAC082-mediated decrease in translation to avoid the use of aberrant or inefficient ribosomes. It would therefore be interesting to systematically assess translation in *imb2 anac082* and RiBi mutants such as *rid2*, *rid3*, and *rh10*^50,67^.

Our study identifies a previously uncharacterized role of an importin-β protein in RiBi. Throughout our experiments, the karyopherin-β KA120 served as a control and consistently yielded negative results. Thus, although we cannot exclude that other karyopherin-βs may share similar functions with IMB2, we do not consider regulation of RiBi as a widespread activity within this protein family. Recent advances in cryo-electron microscopy have generated extensive structural insights into the nucleolar and nuclear process of ribosome biogenesis in animals, fungi, and plants^34,51,68,69^. Given the high conservation of ribosome structure and biogenesis across eukaryotes^70,71^, it is notable that importin-β karyopherins have not been broadly implicated as ribosome biogenesis factors in these systems. It will therefore be of considerable interest to determine whether fungal and animal homologs of IMB2 perform analogous functions. If this role proves to be unique to plants, it will prompt investigations into the evolutionary processes that drove this functional specialization. Regardless, future work should aim to elucidate the structural basis of the IMB2-NUG2 interaction and define the mechanism and precise stage during which IMB2 engages NUG2 IDR to facilitate pre-60S particle translocation from the nucleolus. Additionally, although we did not observe abnormal nucleolar accumulation of selective 40S RPs, we cannot definitively exclude a role for IMB2 in small subunit biogenesis.

---

**Supplementary Fig. 1: Loss of IMB2 induces defense gene transcription but not protein accumulation, related to Fig. 1**.

**a,** GO analysis of the 238 genes with transcripts that are upregulated across *imb2, ka120,* and *cpr5* when compared to WT. Data were retrieved from RNA-seq datasets (GSE311459, GSE147682, PRJNA737003). **b,** Biological replicates of the PR1 protein level detected using anti-PR1 antibody in WT and autoimmune mutants. **c,** Scatterplots displaying the relationship between transcript-level and protein-level fold-changes in *ka120* and *imb2* mutants relative to WT. Significantly upregulated and downregulated DEGs are shown in red and blue, respectively. PR proteins are labeled.

**Supplementary Fig. 2: Identification of IMB2 proxiome using proximity labeling, related to Fig. 2**.

**a,** Inducible biotinylation of proteins using IMB2 as bait in *pIMB2::IMB2-TurboID-HA* / *imb2-1* transgenic Arabidopsis plants. Ten-day-old transgenic seedlings were treated with 50 µM free biotin for 5 hours before total protein extraction. Biotin-treated WT non-transgenic plants were included as control. Aliquots were taken as input, and the rest was subjected to affinity purification by streptavidin-conjugated beads. Immunoblotting was performed with HRP-conjugated streptavidin and anti-HA antibodies. **b,** Scatter plot showing the IMB2 proxiome relative to two controls: WT non-transgenic samples (x-axis) and KA120-TurboID samples (y-axis). Proteins specifically enriched by IMB2 relative to both controls are shown in red. Proteins enriched only relative to WT or only relative to KA120-TurboID are shown in purple and blue, respectively. Proteins without significant enrichment are shown in grey. Known ribosomal and nucleolar proteins are annotated. **c,** Heatmap plotting normalized PSM values of 40S, 60S, and other nucleolar proteins probed by IMB2-TurboID and KA120-TurboID.

**Supplementary Fig. 3: Loss-of-IMB2 leads to nucleolar enlargement, nucleolar accumulation of pre-60S ribosomal proteins, and defects in pre-60S rRNA processing, related to Fig. 3**.

**a,** Subcellular localization of pre-60S ribosomal protein eL8-eGFP coexpressed with the nucleolar marker FIB1-mCherry. Hypocotyl cells of *peL8::eL8-eGFP / 35S::FIB1-mCherry* double transgenic plant in the *imb2* background were imaged. Nu, nucleus (dashed outline, arrow). No, nucleolus (arrowheads). Scale bar = 20 μm. **b,** Representative images of 3D nucleolar surfaces rendered from z-stacked images after deconvolution. Scale bars = 5 μm. **c,** Subcellular localization of pre-60S ribosomal protein uL18-eGFP in WT and *ka120* background. **d,** Subcellular localization of pre-40S ribosomal protein (uS3 and eS26) in hypocotyl cells of transgenic Arabidopsis. Isogenic WT and *imb2* lines were used for imaging in the T2 segregating population. Scale bars = 50 μm. **e,** Western blot analysis of eL8 and uL18 accumulation in WT and *imb2.* Total protein extracts were extracted from transgenic plants and immunoblotted with anti-GFP antibody. Actin is used as a loading control. Repeated three times with similar results. **f,** Diagram of pre-rRNA processing Amplicons 1–7 and C (upper panel, derived from Maekawa et al.^42^) and RT-qPCR quantification of pre-rRNA processing intermediates using Amplicon C as the control (lower panel). Fold changes of expression were normalized to that of WT. Three biological replicates were used. Amplicons 1 and 3 were not detected. Statistical analysis was performed using Student’s T-test (n = 3 biological replicates).

Supplementary Fig. 4: Impaired polysome assembly in the *imb2* mutant, related to Fig. 4.

**a,** Quantification of polysome profile peak areas across independent biological replicates (n = 3), showing derived 40S/80S, 60S/80S, and polysome/80S ratios. Statistical analysis was performed using the Student’s T-test. **b,** Sucrose density gradient-based polysome profiling analysis using isogenic *puL18::uL18-eGFP* transgenic seedlings in WT and *imb2* background. RNA absorbance (260 nm) and GFP emission (530 nm) were monitored continuously. 40S, 60S, 80S, and polysome peaks are marked. **c,** Western blot analysis of uL8-eGFP in polysome profile fractions from b.

**Supplementary Fig. 5: IMB2 interacts with ribosomal biogenesis factors but not ribosomal proteins, related to Fig. 6 and 7**.

**a**, **c,** BiFC assays with indicated constructs transiently expressed in Arabidopsis leaf protoplasts (WT or *imb2* background). FIB1-mCherry was coexpressed as the nucleolar marker, labeling the dense fibrillar component (DFC). Scale bars = 10 µm. Enlarged insets show the nucleolus; dashed lines delineate the nuclear boundary. Inset scale bars = 2 µm. The right panel in a confirms no physical interactions between IMB2 and eL8/uL18 using yeast-two-hybrid assays. **b,** Transient co-expression of NUG2-eGFP or eL8-eGFP with the nucleolar marker FIB1-mCherry in *N. benthamiana* leaf epidermal cells. Measurements of the nucleolar area are shown on the right. Scale bars = 5 µm. Statistical analysis was performed using the Student’s T-test. **d,** Coimmunoprecipitation analysis using transiently expressed IMB2-HA and NUG2-FLAG in *N. benthamiana*. IP was performed using anti-HA beads. **E.** Domain architecture of NUG2 and IUPRED score across the NUG2 amino acid sequence. Scores above 0.5 are considered disordered. Grey dotted bar indicates boundaries for truncational analysis of NUG2^ΔIDR^. Nu, nucleus (dashed outline, arrow). No, nucleolus (arrowheads).

## Supplementary Table

**Table S1. Differentially expression genes identified in the *imb2* mutant compared to WT**

**Table S2. Differentially accumulated proteins identified in the *imb2* and *ka120* mutant compared to WT**

**Table S3. IMB2 proxiome identified by proximity labeling proteomics**

**Table S4. Prediction quality metrics for protein complexes predicted via Colabfold-Multimer Table S5. Primers used in this study.**

## Methods

### Plant material and molecular cloning

The *Arabidopsis thaliana* plants used in this study are of the Col-0 ecotype. T-DNA insertion lines SALK_003127 (*imb2-1*), SAIL_668_D07 (*imb2-2*), SALK_148803 (*ka120-1*) were obtained from the Arabidopsis Biological Resource Center (ABRC). Both *imb2-1* and *imb2-2* are sterile and maintained as heterozygotes. All transgenic plants were generated using floral dip with *Agrobacterium tumefaciens* strain GV3101. The *pIMB2::IMB2-3xHA-TurboID* lines were generated in the *imb2-1* background and selected with Basta in the T1. Ribosomal proteins-eGFP lines (*puS3::uS3-eGFP, peS26::eS26-eGFP, peL8::eL8-eGFP, puL18::uL18-eGFP,* and *peL20::eL20-eGFP*), and *35S::NUG2-eGFP* were established in the *imb2-1* heterozygous background, selected with Hygromycin in the T1 generation, and subsequently segregated to obtain isogenic lines in WT and *imb2-1* homozygous background. *puL18::uL18-eGFP* were additionally established in the *ka120* background. The *35S::FIB1-mCherry* construct was transformed in the *peL8::eL8-eGFP imb2^+/−^* background and the T1 generation was screened using fluorescence microscopy. The *anac082-11* and *anac082-12* alleles were generated by CRISPR/Cas9-mediated gene editing using 35S promoter-driven Cas9 expression. All seeds were surface sterilized, stratified at 4°C for 2 days, and germinated on half-strength Murashige and Skoog (1/2 MS) agar plates. Two-week-old seedlings were transferred to soil and grown at 22°C under a 16 h light/8 h dark photoperiod.

Gateway cloning (Thermo Fisher Scientific) was used to generate constructs for proximity labeling and miRNA-mediated gene silencing. For the proximity labeling construct, the *IMB2* (AT2G16950) genomic fragment including ∼2 kb upstream regulatory sequence and *3xHA-TurboID* cassette were cloned into pBSDONR p1-p4 and pBSDONR p4r-p2 vectors, respectively, using BP cloning (BP Clonase II, Thermo Fisher Scientific). Donor vectors were subsequently recombined into the destination vector through LR cloning (LR Clonase II, Thermo Fisher Scientific). The construction of the artificial microRNA vector targeting *IMB2* was performed as described previously^72^. Briefly, we used the WDR3 tool to design target sequences (http://wmd3.weigelworld.org/cgi-bin/webapp.cgi) and overlapping PCR to generate step-loop structured inserts. These were then first cloned into a pDONR207 entry vector and later into a pEG100 destination vector via BP and LR cloning, respectively. In-Fusion cloning (Vazyme) was used to create constructs for protein localization/co-localization and BiFC. Genomic fragments encoding ribosomal proteins, including *uS3* (AT2G31610)*, eS26* (AT2G40510)*, eL8* (AT3G62870)*, uL18* (AT5G39740), and *eL20* (AT2G34480) were cloned as eGFP fusions into a pTF486 and a modified pCambia1300 binary vector containing a pTF486 multiple cloning site. Each construct includes approximately 1.5-2 kb of upstream regulatory sequence to drive native promoter expression. The *NUG2* (AT1G52980), *FIB1* (AT5G52470), *KA120* (AT3G08960), and *IMB2* genomic fragments were all cloned into pUC18HE and a modified pCambia1300 binary vectors under the 35S promoter, generating NUG2–eGFP, FIB1–mCherry, mCherry-KA120, and IMB2–mCherry fusions. Genomic fragments encoding the additional ribosomal proteins *uL23, uL16, uL4, uL30, eL13,* and *uS19* were cloned as eGFP fusions into a modified pCambia1300 binary vector under the 35S promoter for transient expression in leaf protoplasts. For BiFC analysis, *NUG2, eL8, uL18, KA120,* and *IMB2* genomic fragments were cloned into a pTF486 vector modified with either the N- or C-terminal fragment of split-eYFP under the 35S promoter, generating NUG2-eYFP^C^, eL8-eYFP^C^, uL18-eYFP^C^, KA120-eYFP^N^, and IMB2-eYFP^N^. The same was done to generate NUG2^ΔIDR^-eGFP and NUG2^ΔIDR^-eYFP^C^ fusions from inserts amplified from cDNA template. For CRISPR/Cas9 constructs, single guide RNA (sgRNA) sequences targeting *ANAC082* (AT5G09330) were designed using CRISPR-PLANT v2 (https://www.genome.arizona.edu//crispr2/) and incorporated into primers for the amplification of sgRNA scaffold from the pCBC-DT1T2 vector template. Fragments were assembled by Golden Gate cloning into a modified pHEE401 binary vector containing egg cell promoter-driven Cas9. All primers used for cloning and PCR-based genotyping are listed on Table S5.

### RNA-sequencing

For RNA-seq analysis, total RNA was isolated from the entire rosette of 4-week-old WT and *imb2-1* plants. cDNA generation, mRNA-seq library construction, quality control, library sequencing using Illumina HiSeq X Ten, mapping of sequence reads to Arabidopsis reference genome (TAIR10), and generation of the total number of uniquely mapped reads was conducted by Novogene Bioinformatic Technology (https://en.novogene.com/). Sequencing read counts were quality-checked to remove low-quality reads. Cleaned reads were aligned to the reference genome of Arabidopsis (TAIR10) using Hisat2 (v.2.1.0, https://daehwankimlab.github.io/hisat2/). SAMtools (v.1.14, https://www.htslib.org/) was used to sort and convert SAM files to BAM files. Read counts of each gene were generated using HTseq-count with the default parameters. Differentially expressed genes were analyzed using the DESeq2 package in R. The transcriptomic dataset was deposited to the Gene Expression Omnibus (GEO: GSE311459). Three biological replicates were used.

### Pathogen assays

The bacterial strains *Pst*DC3000, *Pst*DC3000/AvrRps4, and *Pst*DC3000/AvrRpt2 were cultured at 28 °C on a modified LB medium supplemented with 25 µg/mL rifampicin. For strains carrying Avr genes, 50 µg/mL kanamycin was additionally included. To assess pathogen growth, four-week-old Arabidopsis leaves were infiltrated by hand with bacterial suspensions adjusted to an OD_600nm_ of 0.001. Leaf discs were harvested 3 days post inoculation. Four discs from separate plants were combined to form one sample. The collected tissue was homogenized in 500 µl of 10 mM MgCl₂, serially diluted, and plated onto selective LB medium containing the relevant antibiotics. Colony numbers were determined after two days of incubation at 28 °C, and values were expressed as colony-forming units (cfu) normalized to leaf area (cm²).

### Mass spectrometry

One month old leaves of WT, *imb2-1*, and *ka120-1* were used for total protein extraction. Tissue lysates were separated by SDS-PAGE, which was run briefly to allow protein entry. For each sample, the lane was sliced into three fractions spanning the well to the dye front. Each fraction was subjected to in-gel digestion. WT and both mutant groups were analyzed in duplicate. Peptides were desalted using C18 ZipTips (Millipore). LC-MS/MS was carried out on a Orbitrap Eclipse Tribrid Mass Spectrometer (Thermo Fisher), equipped with an Easy LC 1200 UPLC liquid chromatography system (Thermo Fisher). Peptides were first trapped using a trapping column (Acclaim PepMap 100 C18 HPLC, 75 μm particle size, 2 cm bed length), then separated using analytical column AUR3-25075C18, 25CM Aurora Series Emitter Column (25 cm x 75 µm, 1.7 µm C18) (IonOpticks). The flow rate was 300 nL/min. Peptides were eluted by a gradient from 3 to 28 % solvent B (80 % acetonitrile, 0.1 % formic acid) over 106 min and from 28 to 44 % solvent B over 15 min, followed by a short wash (15 min) at 90 % solvent B.

Data dependent acquisition was carried out with the following parameters. Precursor scan was from mass-to-charge ratio (m/z) 375 to 1600 (resolution 120,000; AGC 200,000, maximum injection time 50ms, Normalized AGC target 50%, RF lens (%) 30) and the most intense multiply charged precursors were selected for fragmentation (resolution 15,000, AGC 5E4, maximum injection time 22ms, isolation window 1.4 m/z, normalized AGC target 100%, include charge state=2-8, cycle time 3 s). Peptides were fragmented with higher-energy collision dissociation (HCD) with normalized collision energy (NCE) 27. Dynamic exclusion was enabled for 30s.

Raw data were processed using FragPipe (version 22.0). Database searching was performed against the Araport11 Arabidopsis Thaliana proteome (Araport11_pep_20250214, downloaded 02/14/2025; 48,354 entries). In MSFragger (version 4.1), the precursor mass tolerance was set to 10 ppm and the fragment mass tolerance to 20 ppm. Carbamidomethylation of cysteine was set as a fixed modification. Variable modifications included protein N-terminal acetylation, peptide N-terminal glutamine to pyroglutamate conversion, and methionine oxidation. Up to one missed cleavage and a maximum of two variable modifications per peptide were allowed. IonQuant (version 1.10.27) was used for quantification, with MaxLFQ enabled, a minimum ion count of two, and match-between-runs enabled. The false discovery rate was set at 1% for both peptide and protein levels. MaxLFQ intensity values were log2-transformed for downstream analysis. LFQ intensities were imported to Perseus (ver. 2.1.3) and filtered with the following features: Organism that was not *Arabidopsis thaliana* was filtered out. Data was log2 transformed and rows that were not identified in at least two replicates of one sample group were removed. Missing values were imputed from normal distribution (width = 0.3, down shift = 1.8, total matrix mode). Collected protein enrichment data (label-free quantification or LFQ) and peptide spectrum match data were integrated, normalized, and analyzed using the DEP package in R.

### Protein extraction and Western blotting

For any genetic background, 4-week-old Arabidopsis leaves were weighed to standardize biomass across samples. Tissues were then flash-frozen, ground to a fine powder, and resuspended in 2X SDS buffer with 0.1% β-mercaptoethanol. After thorough vortexing, samples were centrifuged at 16,200 *g* for 15 min at 4 °C, boiled for 15 minutes, and analyzed via SDS–PAGE. Western blotting was used to verify PR1 and Actin expression using anti-PR1 antibody (1:3000, PhytoAB) and anti-Actin antibody (1:5000, PhytoAB). For both, goat anti-rabbit IgG-HRP secondary antibody was used (1:10000, Thermo Scientific).

### Proximity labeling and affinity purification

The proximity labeling, protein extraction, and affinity purification were performed based on previously described methods^26,73^. Briefly, 14-day-old WT and *npIMB2:IMB2-3xHA-TurboID / imb2-1* transgenic seedlings were harvested and incubated in water with or without 50 μM free biotin (Sigma) for 5 hours. Two biological replicates were collected per treatment group per genotype, with approximately 0.5 g of fresh seedlings per sample. After treatment, samples were immediately flash-frozen in liquid nitrogen and stored at −80°C until processing. Total protein was extracted by grinding plant material with a mortar and pestle in liquid nitrogen. Homogenized tissue was resuspended in protein extraction buffer composed of 50 mM Tris (pH 7.5), 150 mM NaCl, 0.5% Triton X-100, 0.5% Nonidet P-40, 0.5% Nadeoxycholate, a plant protease inhibitor cocktail (cOmplete, Roche), 1 mM PMSF, and 40 mM MG132. Protein extracts were clarified by centrifugation at 16,000 × g for 15 minutes at 4°C. Free biotin was removed from biotin-treated samples using PD-10 desalting columns (Cytiva) according to the manufacturer’s instructions. For affinity purification, streptavidin-coated magnetic beads (Dynabeads MyOne Streptavidin C1, Invitrogen) were incubated with desalted protein extracts overnight at 4°C with gentle rotations. Beads were then washed five times with extraction buffer, with each wash consisting of 5-minute incubations at 4°C followed by magnetic separation. Bound proteins were eluted by resuspending beads in a 2x SDS-loading buffer and boiling for 15 minutes. Aliquots were taken for analysis through SDS-PAGE. Bait protein expression was verified by Western blot using anti-HA antibody (1:1000, Roche) and goat anti-rat IgG-HRP secondary antibody (1:10,000, Thermo Scientific). Inducible total protein biotinylation as well as affinity purification were assessed by Western blotting with streptavidin-HRP conjugate (1:1000, Abcam). Digestion on-beads, clean-up of peptides, and LC-MS/MS analysis were all carried out as described previously^26,73^. Proteomic analysis was performed with Scaffold 5 (Proteome Software) and MSFragger 3.2^74^. Collected protein enrichment data (LFQ) and peptide spectrum match data were integrated, normalized, and analyzed using the DEP package in R. Data from biotin treated *pKA120-KA120-TurboID* and WT seedlings from previous work published by our group was used as control (PXD032906 and PXD040403).

### Protoplast isolation and transformation

High-concentration plasmid DNA (∼1000 ng/μl) used for protoplast transfection was purified using ZymoPURE Plasmid Miniprep Kit (Zymo Research). Arabidopsis mesophyll cells protoplasts were isolated and transformed as described elsewhere^26^. In brief, rosette leaves from five large, four-week-old Arabidopsis plants were sliced into ∼0.5 mm strips using a razor blade and immediately transferred into enzymolysis solution containing 0.4 M mannitol, 3% (w/v) cellulase R-10, and 0.8% (w/v) maceroenzyme R-10 (Yakult pharmaceutical IND. CO) for 3 hours at room temperature on an orbital shaker at 45 RPM. Following enzymatic digestion, protoplasts were filtered through a 40 μm cell strainer and collected by centrifugation at 100 × g for 2 minutes. Protoplasts were resuspended in W5 solution (2 mM MES pH 5.7, 154 mM NaCl, 125 mM CaCl₂, 5 mM KCl) and counted using a hemocytometer. For transformation, 200 μl of protoplast suspension (containing approximately 2 × 10⁵ cells) was mixed with 10 μg of each plasmid DNA in MMG solution (4 mM MES pH 5.7, 0.4 M mannitol, 15 mM MgCl₂). Polyethylene glycol (PEG)-mediated transformation was performed by adding an equal volume of PEG solution (40% PEG 4000, 0.2 M mannitol, 0.1 M CaCl₂) and incubating for 15 minutes at room temperature. Transformed protoplasts were diluted with W5 solution and incubated overnight at 22°C in the dark before microscopy analysis.

### Microscopy and Deconvolution

To image Arabidopsis plants, 14-day-old seedlings were used to allow *imb2* seedlings enough time to develop. Seedlings were mounted in water and images were obtained via confocal microscopy with either a Zeiss LSM710 upright microscope or a Zeiss LSM880 inverted microscope equipped with a GaAsP detector. For measuring plant nucleolar volumes, Z-stacks images of seedling nucleoli were obtained using an LSM880 inverted confocal microscope. Huygens Professional Software (Scientific Volume Imaging) was used to deconvolve Z-stacked images and Imaris Analysis Software (Oxford Instruments) was used for creating three-dimensional visualizations of deconvolved images and measuring their volumes.

### Polysome profiling and gradient fractionation

To carry out polysome profiling for measuring either mRNA or protein in polysome fractions, ∼1 g of 14-day-old seedlings were grown on ½ MS plates, flash frozen with liquid nitrogen, and ground using mortar and pestle for 15 minutes. Tissue powder was weighed and resuspended using polysome extraction buffer (200 mM Tris-HCl pH 8.8, 0.2 M KCl, 35 mM MgCl_2_, 25 mM EGTA, 1% Brij-35, 1% Triton X-100, 1% NP-40, 1% Tween 20, 1% Sodium deoxycholate, 1% Polyoxyethylene 10 tridecyl ether, 5 mM DTT, 1 mM PMSF, 50 µg/ml cycloheximide, 50 µg/ml chloramphenicol, 1x proteasome inhibitor cocktail, 100 U/ml RNase inhibitor (Invitrogen)). The samples were homogenized with a vortex and incubated on ice for 15 minutes before centrifugation at 15,000 RPM for 15 minutes at 4°C. The supernatant was collected and loaded onto a 12 ml 10-50% sucrose gradient (Beckman, #344060), leaving an aliquot for total RNA extraction. The gradients were ultracentrifuged at 35,000 RPM for 3 hours at 4°C in a Beckman Coulter Optima XL-70 ultracentrifuge with a SW 40 Ti swinging bucket rotor. A Biocomp gradient station with a TRIAX full spectrum flow cell for UV/fluorescence detection and a Gilson fraction collector was used to continuously monitor RNA concentration at 600 nm and GFP intensity at 530 nm. An equal volume of TRIzol reagent (Invitrogen) was added to fractions collected for RNA extraction (see protocol below for the rest). For protein analysis via Western blot, two volumes of 99% ethanol were added to the collected fractions, mixed thoroughly, and incubated at 4°C overnight. The solution was centrifuged at 15,000 RPM for 15 minutes at 4°C and the protein pellets were washed with 70% ethanol once. The pellets were then resuspended with 2X SDS buffer with 0.1% β-mercaptoethanol and analyzed via SDS-PAGE as described earlier. *puS3::uS3-eGFP* transgenic seedlings were used for polysome profiling and fractional protein analysis of the small-subunit RP *uS3*.

### RNA Extraction and RT-qPCR

For RT-qPCR, RNA was extracted from either total cell lysate aliquots or polysome fractions by adding an equal volume of TRIzol (Invitrogen). Samples were incubated at room temperature for 5 min, mixed with chloroform (0.2 volumes), vortexed vigorously, and incubated for an additional 5 min. Samples were then centrifuged at 15,000 RPM for 15 min at 4°C to separate aqueous and organic phases. The aqueous phase was transferred to a fresh tube and mixed with an equal volume of ice-cold isopropanol. RNA was precipitated for 10 min at room temperature and pelleted by centrifugation at 15,000 RPM for 15 min at 4°C. The pellet was washed with 75% ethanol (DEPC-treated), centrifuged at 7,600 RPM for 5 min, air-dried for 10 min, and resuspended in DEPC-treated water at 55°C for 15 min before measuring RNA concentration using Nanodrop. For first-strand cDNA synthesis, 1 µg of RNA was processed using the Maxima First Strand cDNA Synthesis Kit (Thermo Fisher). qPCR was then done using PowerUp SYBR Green Master Mix (Thermo Fisher). All primers used for qPCR are provided in Table S5. *ACT2* was used as the reference gene.

### Bioinformatic analyses

GO term enrichment analysis was performed using the ClusterProfiler package in R. Protein complex structures were predicted in batch using ColabFold (v1.5.5) and individually for the NUG2-IMB2 complex with AlphaFold3. The NUG2 intrinsically disordered regions (IDRs) were analyzed using IUPRED3. Structural models were visualized and rendered with UCSF ChimeraX and PyMOL. Phenotypic and subcellular quantifications were conducted using Fiji (v2.17.0). Specifically, this included measurements of rosette leaf area, root length, nuclear area, and fluorescence intensity, as well as the calculation of radial intensity profiles through the Radial Profile plugin. Statistical analysis and data plotting were performed using Origin Pro and Python.

### Ribosome profiling

Ribosome profiling was performed as described previously^47^. Briefly, approximately 2 g of leaf tissue from 4-week-old soil-grown plants were ground in liquid nitrogen and lysed for 10 min on ice after resuspension with 15 ml extraction buffer (200 mM Tris-HCl pH 8.0, 100 mM KCl, 50 mM EGTA pH 8.0, 70 mM MgCl_2_, 250 mM sucrose, 1% Triton X-100, 10 mM DTT, 50 µg/ml cycloheximide, and 50 µg/mL chloramphenicol). Lysates were clarified by sequential centrifugation at 3,000 g for 3 min and 16,000 g for 15 min at 4°C. A 250 µl aliquot was reserved for total RNA extraction. The remaining supernatant was loaded onto a 1 ml sucrose cushion (400 mM Tris-HCl pH 8.0, 200 mM KCl, 5 mM EGTA pH 8.0, 35 mM MgCl_2_, 1.75 M sucrose, 5 mM DTT, 50 µg/mL cycloheximide, and 50 µg/mL chloramphenicol) and ultracentrifuged at 38,000 rpm for 4:00 hours at 4°C (Hitachi CP80NX P40ST rotor). Pellets were washed twice with cold water, resuspended in 400 µl buffer (20 mM Tris-HCl pH 8.0, 150 mM NaCl, 5 mM MgCl_2_, 1 mM DTT, 50 µg/ml cycloheximide, and 50 µg/mL chloramphenicol), and digested with 5 µl RNase T1 (ThermoFisher) for 60 min at room temperature. The supernatant was resolved on a 15%–60% sucrose gradient via ultracentrifugation at 38,000 rpm for 4:30 hours at 4°C (Hitachi CP80NX P40ST rotor). The 80S fraction from the digested supernatant was collected, and ribosome-protected fragments were extracted using TRIzol (Invitrogen) without rRNA depletion. Libraries were constructed and sequenced on an Illumina NovaSeq X Plus by Berry Genomics.

Sequencing reads were quality-filtered and adapter-trimmed with fastp (version 0.24.2). Ribosomal RNAs and chloroplast- and mitochondrion-encoded RNAs were removed by alignment with bowtie2 (version 2.5.1). The remaining reads were aligned to the *Arabidopsis thaliana* reference genome (TAIR10) using STAR (version 2.7.11b), and alignments were sorted and converted from SAM to BAM format with SAMtools (version 1.17, https://www.htslib.org/). Gene-level read counts were generated with HTSeq-count using the Araport11 annotation, which is built on the TAIR10 assembly. Metagene analysis of ribosome-protected fragments (RPFs), including read-length distribution, P-site assignment, and periodicity quality control, was performed with RiboMiner using the Araport11 genome annotation^75^.

## Acknowledgments

We thank Drs. Denise Schichnes and Juliana Cho from the Rausser College of Natural Resources Biological Imaging Facility at UC Berkeley for assistance with fluorescence imaging; Drs. Nicholas Ingolia, Jamie Cate, Rachel Baum, and Kristina Boyko for assistance with polysome profiling.

## Author contribution

E.C., M.J., and Y.G. designed the research. E.C. and M.J. performed polysome profiling. E.C., R.K.M., and O.X. performed molecular cloning and microscopy analysis. S.X. and A.V.R performed mass spectrometry analysis. E.C. performed all other experiments. All authors analyzed the data, discussed the results, and edited the manuscript.

## Data availability

Raw data files for the RNA-seq have been deposited into the NCBI GEO under accession number GSE311459 and are publicly available. Raw data files for Ribo-seq have been deposited into the NCBI GEO under accession number GSE310544 and are publicly available. Raw data files for mass spectrometry reanalysis are publicly available at the ProteomeXchange Consortium (Identifier: PXD071489 and PXD071595).

