## Supplemental Figure 1 for "A transport-independent role for importin-β ensures proper ribosome biogenesis and translation"

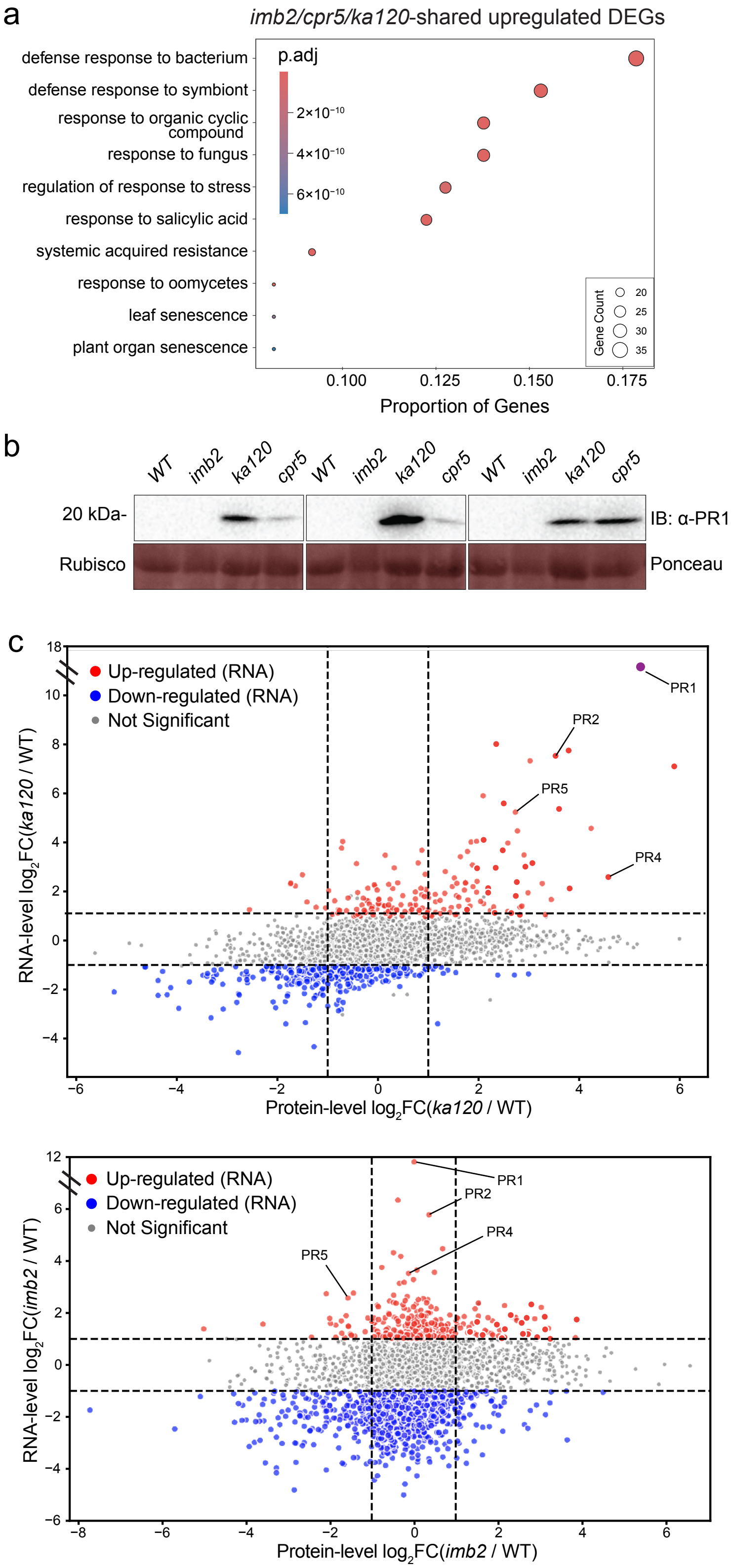


**Supplementary Fig. 1: Loss of IMB2 induces defense gene transcription but not protein accumulation, related to Fig. 1.**

**a,** GO analysis of the 238 genes with transcripts that are upregulated across *imb2, ka120*, and *cpr5* when compared to WT. Data were retrieved from RNA-seq datasets (GSE311459, GSE147682, PRJNA737003). **b,** Biological replicates of the PR1 protein level detected using anti-PR1 antibody in WT and autoimmune mutants. **c,** Scatterplots displaying the relationship between transcript-level and protein-level fold-changes in *ka120* and *imb2* mutants relative to WT. Significantly upregulated and downregulated DEGs are shown in red and blue, respectively. PR proteins are labeled.
