## Supplemental Figure 2 for "A transport-independent role for importin-β ensures proper ribosome biogenesis and translation"

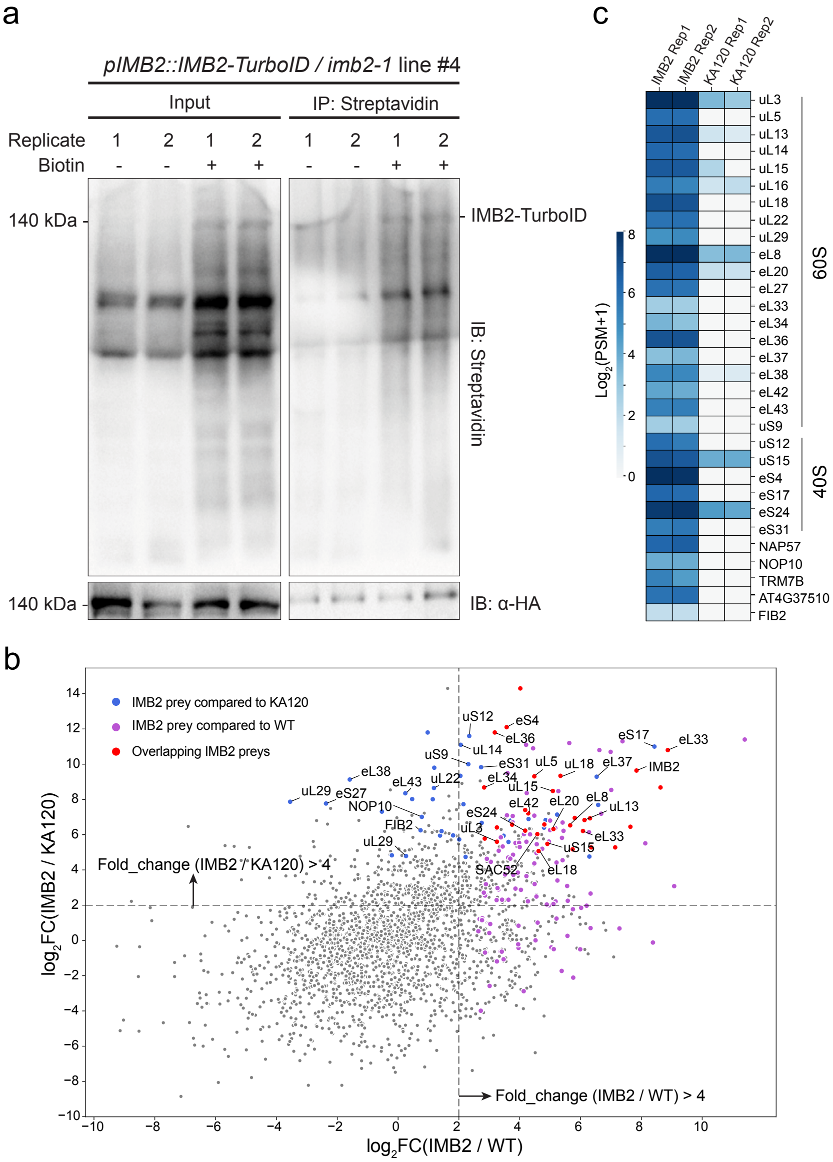


**Supplementary Fig. 2: Identification of IMB2 proxiome using proximity labeling, related to Fig. 2.**
**a,** Inducible biotinylation of proteins using IMB2 as bait in *pIMB2::IMB2-TurboID-HA / imb2-1* transgenic Arabidopsis plants. Ten-day-old transgenic seedlings were treated with 50 µM free biotin for 5 hours before total protein extraction. Biotin-treated WT non-transgenic plants were included as control. Aliquots were taken as input, and the rest was subjected to affinity purification by streptavidin-conjugated beads. Immunoblotting was performed with HRP-conjugated streptavidin and anti-HA antibodies. **b,** Scatter plot showing the IMB2 proxiome relative to two controls: WT non-transgenic samples (x-axis) and KA120-TurboID samples (y-axis). Proteins specifically enriched by IMB2 relative to both controls are shown in red. Proteins enriched only relative to WT or only relative to KA120-TurboID are shown in purple and blue, respectively. Proteins without significant enrichment are shown in grey. Known ribosomal and nucleolar proteins are annotated. **c,** Heatmap plotting normalized PSM values of 40S, 60S, and other nucleolar proteins probed by IMB2-TurboID and KA120-TurboID.
