## Supplemental Figure 3 for "A transport-independent role for importin-β ensures proper ribosome biogenesis and translation"

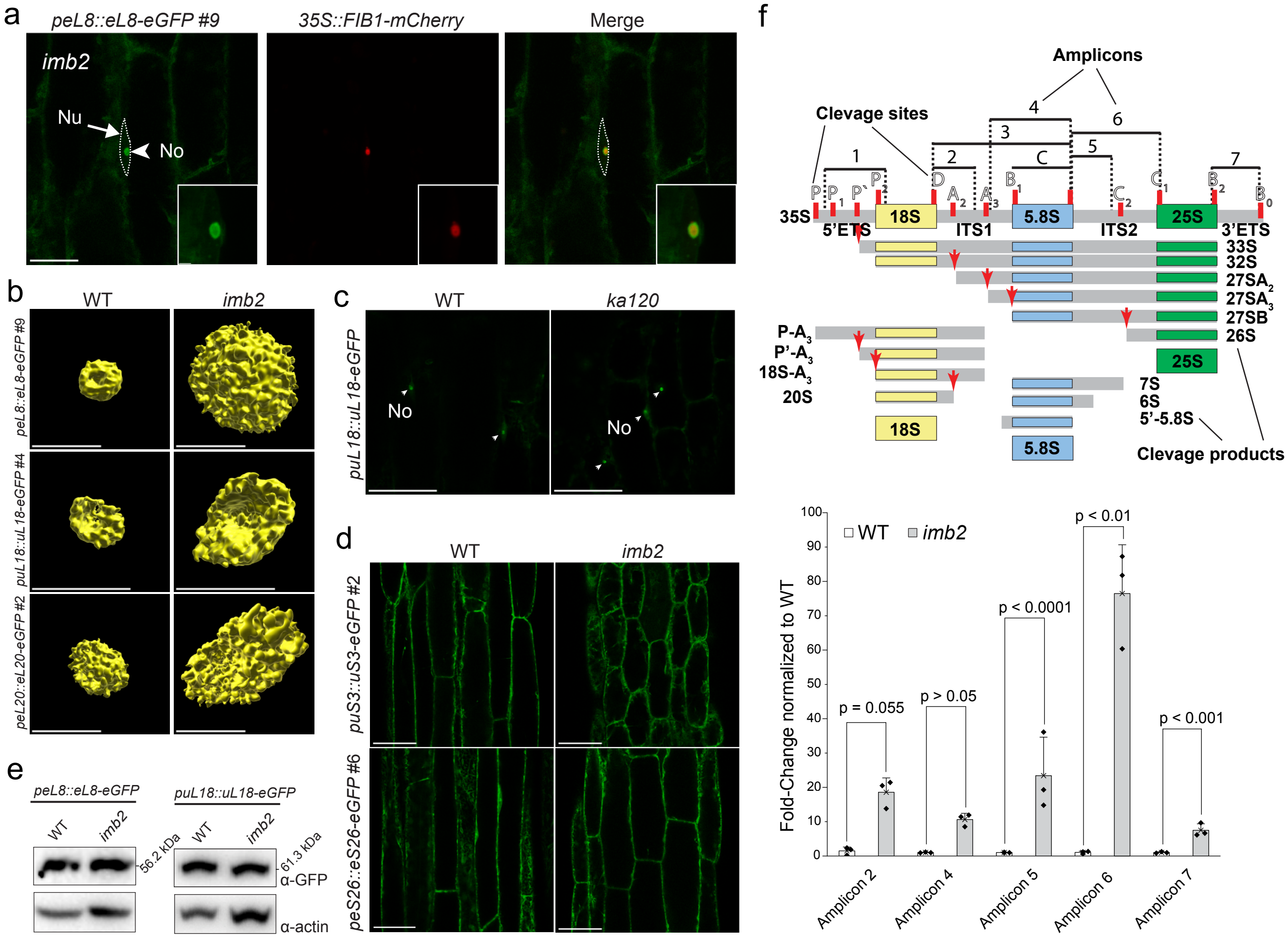


**Supplementary Fig. 3: Loss-of-IMB2 leads to nucleolar enlargement, nucleolar accumulation of pre-60S ribosomal proteins, and defects in pre-60S rRNA processing, related to Fig. 3.**

**a,** Subcellular localization of pre-60S ribosomal protein eL8-eGFP coexpressed with the nucleolar marker FIB1-mCherry. Hypocotyl cells of *peL8::eL8-eGFP / 35S::FIB1-mCherry* double transgenic plant in the *imb2* background were imaged. Nu, nucleus (dashed outline, arrow). No, nucleolus (arrowheads). Scale bar = 20 µm. **b,** Representative images of 3D nucleolar surfaces rendered from z-stacked images after deconvolution. Scale bars = 5 µm. **c,** Subcellular localization of pre-60S ribosomal protein uL18-eGFP in WT and *ka120* background. **d,** Subcellular localization of pre-40S ribosomal protein (uS3 and eS26) in hypocotyl cells of transgenic Arabidopsis. Isogenic WT and *imb2* lines were used for imaging in the T2 segregating population. Scale bars = 50 µm. **e,** Western blot analysis of eL8 and uL18 accumulation in WT and *imb2*. Total protein extracts were extracted from transgenic plants and immunoblotted with anti-GFP antibody. Actin is used as a loading control. Repeated three times with similar results. **f,** Diagram of pre-rRNA processing Amplicons 1–7 and C (upper panel, derived from Maekawa et al., 2018) and RT-qPCR quantification of pre-rRNA processing intermediates using Amplicon C as the control (lower panel). Fold changes of expression were normalized to that of WT. Three biological replicates were used. Amplicons 1 and 3 were not detected. Statistical analysis was performed using Student’s T-test ($n = 3$ biological replicates).
