## Supplemental Figure 4 for "A transport-independent role for importin-β ensures proper ribosome biogenesis and translation"

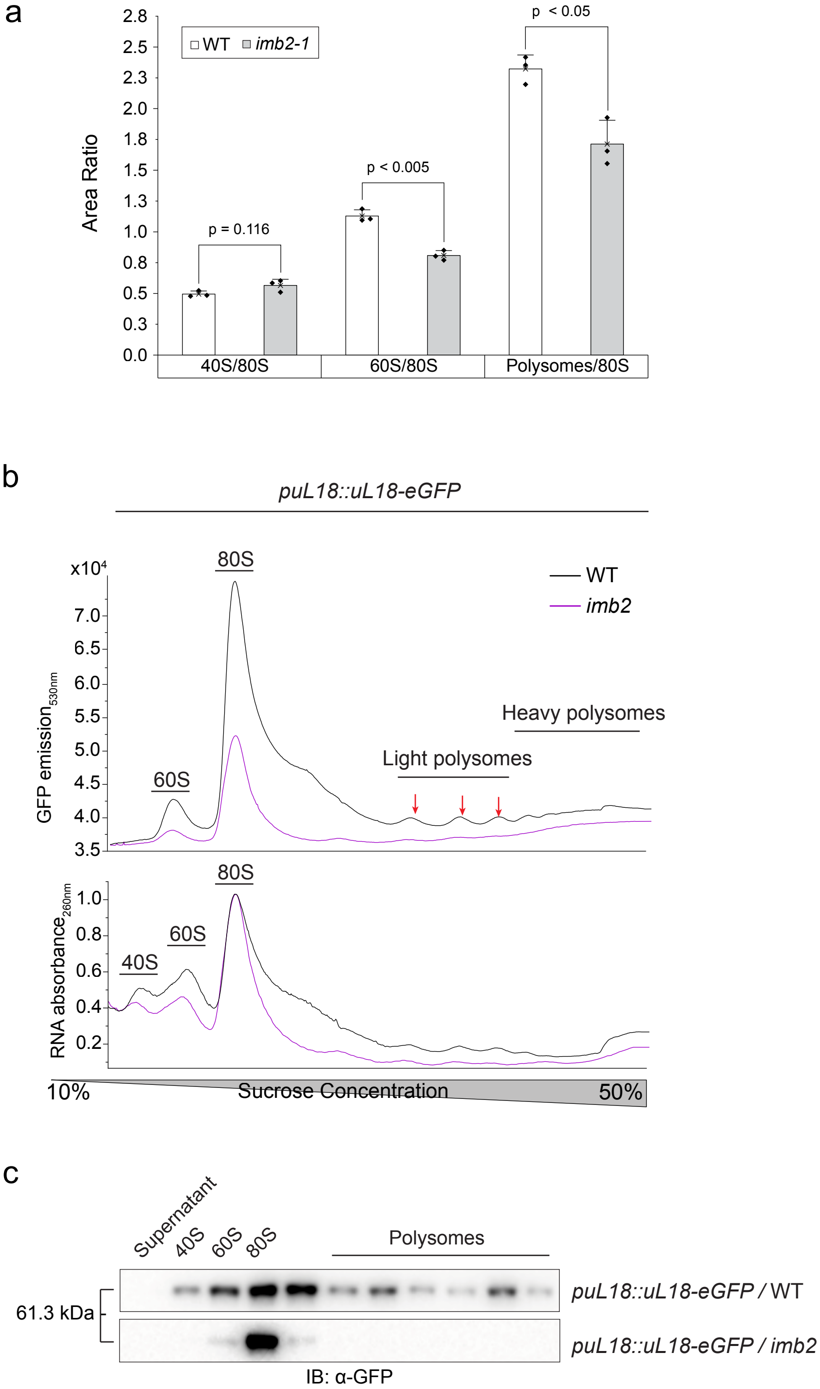



**Supplementary Fig. 4: Impaired polysome assembly in the *imb2* mutant, related to Fig. 4.**

**a,** Quantification of polysome profile peak areas across independent biological replicates (n = 3), showing derived 40S/80S, 60S/80S, and polysome/80S ratios. Statistical analysis was performed using the Student's T-test. **b,** Sucrose density gradient-based polysome profiling analysis using isogenic *puL18::uL18-eGFP* transgenic seedlings in WT and *imb2* background. RNA absorbance (260 nm) and GFP emission (530 nm) were monitored continuously. 40S, 60S, 80S, and polysome peaks are marked. **c,** Western blot analysis of uL18-eGFP in polysome profile fractions from b.
