## Supplemental Figure 5 for "A transport-independent role for importin-β ensures proper ribosome biogenesis and translation"

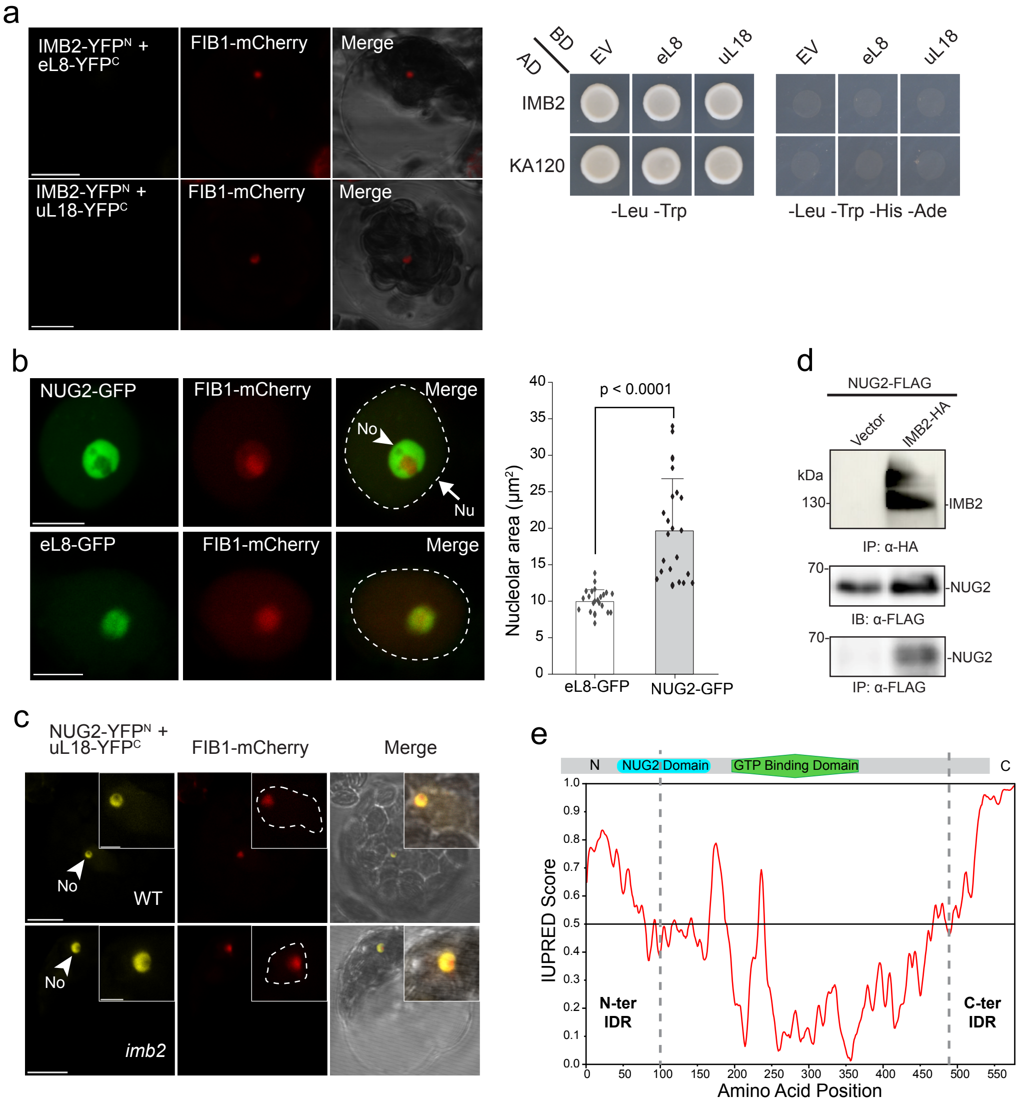



**Supplementarty Fig. 5: IMB2 interacts with ribosomal biogenesis factors but not ribosomal proteins, related to Fig. 6 and 7.**

**a, c,** BiFC assays with indicated constructs transiently expressed in Arabidopsis leaf protoplasts (WT or *imb2* background). FIB1-mCherry was coexpressed as the nucleolar marker, labeling the dense fibrillar component (DFC). Scale bars = 10 μm. Enlarged insets show the nucleolus; dashed lines delineate the nuclear boundary. Inset scale bars = 2 μm. The right panel in a confirms no physical interactions between IMB2 and eL8/uL18 using yeast-two-hybrid assays. **b,** Transient co-expression of NUG2-eGFP or eL8-eGFP with the nucleolar marker FIB1-mCherry in *N. benthamiana* leaf epidermal cells. Measurements of the nucleolar area are shown on the right. Scale bars = 5 μm. Statistical analysis was performed using the Student's T-test. **d,** Coimmunoprecipitation analysis using transiently expressed IMB2-HA and NUG2-FLAG in *N. benthamiana*. IP was performed using anti-HA beads. **e,** Domain architecture of NUG2 and IUPRED score across the NUG2 amino acid sequence. Scores above 0.5 are considered disordered. Grey dotted bar indicates boundaries for truncational analysis of NUG2$^{\Delta IDR}$. Nu, nucleus (dashed outline, arrow). No, nucleolus (arrowheads).
